# Proteome-wide alanine scanning using mistranslation maps thermal stability of over 50,000 protein variants

**DOI:** 10.64898/2026.12.08.769049

**Authors:** Matthew D. Berg, Ricard A. Rodriguez-Mias, Alexis T. Chang, Kyle N. Hess, Judit Villén

## Abstract

DNA sequencing uncovers protein-coding variants far faster than their functional consequences can be determined. Closing this gap requires measuring variant effects across entire proteomes, but current approaches do not scale beyond one protein at a time. Here, we establish a proteome-wide approach to determine variant impact using engineered tRNAs that mis-incorporate alanine during translation, creating variants across all expressed proteins. Applying thermal proteome profiling and mass spectrometry to these variants, we quantify the stability impact of 52,300 alanine substitutions across nearly 2,000 yeast proteins. The dataset defines structural determinants of stability and identifies residues that mediate oligomeric assembly. Mapped onto human orthologs, substitution-sensitive positions are enriched for pathogenic variants, providing biophysical evidence to prioritize variants of uncertain significance. Our work establishes a proteome-wide alanine scanning approach adaptable to other substitutions and biochemical properties and demonstrates how the measured stability effects can generate mechanistic hypotheses for individual proteins.

## MAIN TEXT

Genetic variants that alter protein sequence are a primary source of phenotypic variation in all organisms, changing protein structure and function in ways that range from beneficial to detrimental. Our ability to identify genetic variants in different organisms, including humans, has vastly outpaced our capacity to interpret their functional effects (*1–4*). From a human health perspective, only 2% of variants that alter protein sequence have ClinVar annotations and over 80% of ClinVar variants are of uncertain significance (*5*, *6*). As protein variants play a critical role in shaping evolution, physiology, and disease, interpreting the functional and molecular impacts of all possible amino acid substitutions across whole proteomes remains a fundamental challenge.

Traditionally, mutational impacts have been investigated one protein at a time through targeted mutagenesis and functional characterization (*7*). Deep mutational scanning can measure thousands of variants of a single gene in parallel, but each experiment requires cloning a variant library and developing a selection or screen that couples genotype to a measurable phenotype (*8*). Both the library and assay must be tailored to the protein under study, which has prevented these methods from scaling to entire proteomes. Computational predictors of mutational impact can be applied across whole proteomes (*9–12*), but typically only classify substitutions as deleterious or benign and often do not reveal how a mutation disrupts protein structure or function. Bridging this gap requires experimental strategies that combine the mechanistic resolution of direct biophysical measurements with the scale of proteome-wide methods, reporting on diverse protein properties without the burden of building custom variant libraries for every gene.

To address these problems, we developed Miro (*13*), an approach to systematically evaluate the functional consequences of amino acid substitutions across entire proteomes. By inducing errors in protein translation, we generate proteomes of co-existing wild-type and variant proteins *in vivo*, which are then characterized using biochemical assays and quantitative mass spectrometry.

Here, we scale Miro to perform proteome-wide alanine scanning, using engineered tRNAs to substitute alanine at thousands of positions across the *Saccharomyces cerevisiae* proteome. We then measure the effect of each substitution on protein stability using a lysate-based thermal stability assay coupled with multiplexed mass spectrometry. Beyond establishing a scalable strategy for mapping sequence-function relationships, we uncover functionally important residues, identify structural determinants of protein stability and mechanisms of oligomeric assembly, and demonstrate how this approach can prioritize candidate pathogenic variants underlying human disease.

### Proteome-wide profiling of alanine substitution effects on protein stability using mistranslating tRNAs

To generate proteome-wide alanine substitutions, we used a collection of 44 engineered alanine tRNA variants (*14*). Each tRNA variant carries a mutated anticodon that decodes a non-alanine codon. Because the alanyl-tRNA synthetase recognizes a G3:U70 base pair in the acceptor stem rather than the anticodon (*15–17*), these variants are still charged with alanine and mis-incorporate it at the non-alanine codons they now decode. Collectively, the engineered tRNAs decode codons for 17 of the 20 canonical amino acids, enabling alanine substitutions at all positions except lysine, tryptophan, and cysteine. Mistranslation frequencies across the collection range from 0.1% to 14.4% (Figure S1).

To measure the impact of each alanine substitution on protein thermal stability, we applied a modified version of the Proteome Integral Solubility Alteration (PISA) assay to the variants generated by mistranslation (*18*, *19*; **Figure 1A**). For each mistranslating tRNA, lysate was aliquoted and heated to different temperatures to induce protein denaturation and aggregation. A matched set of lysate aliquots was held at 30°C to normalize for protein abundance, since alanine-substituted proteins generated by mistranslation are less abundant than their wild-type counterparts. The heated aliquots were then pooled, as were the 30°C reference aliquots, and each pool was centrifuged. Soluble protein was digested into peptides and labelled with tandem mass tags to multiplex replicates before quantification by mass spectrometry. For each peptide, relative thermal stability (Rs) was calculated as the ratio between peptide abundance in the heat-treated sample versus the 30°C reference, representing the fraction of the protein that remained soluble after thermal denaturation.

**Figure 1.**
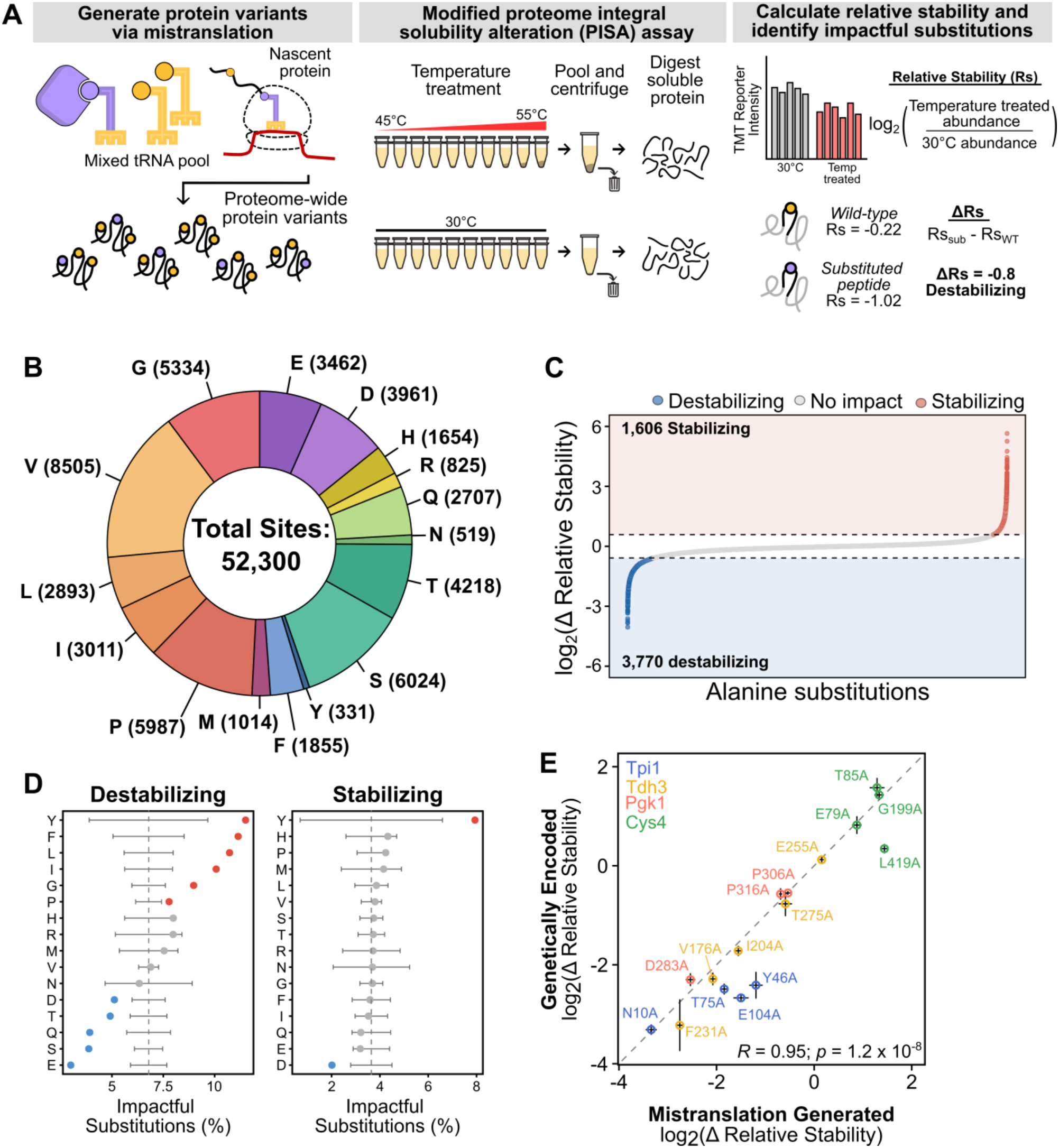
Proteome-wide alanine scanning captures thermal stability impacts of alanine substitutions. **(A)** Overview of workflow. Engineered alanine tRNAs with non-alanine anticodons are charged with alanine and mis-incorporate stochastically across the proteome creating protein variants for all expressed proteins. Lysate from strains expressing these engineered mistranslating tRNAs are subjected to a modified PISA assay to determine thermal stability of each wild-type and variant protein. Peptide abundance from the soluble fraction is quantified by mass spectrometry and the relative stability (Rs) of each peptide is calculated. By comparing the Rs of alanine-substituted peptides to their wild-type counterparts, substitutions that alter thermal stability are identified. **(B)** Donut plot representing the number of measured alanine substitutions at each amino acid. **(C)** Rank plot of all alanine substitutions showing the distribution of destabilizing (blue), stabilizing (red), and neutral (grey) substitutions across the proteome. Dashed lines indicated a 1.5-fold change threshold. **(D)** Proportion of alanine substitutions per wild-type amino acid classified as either destabilizing (left) or stabilizing (right). Points show the observed proportion for each residue and the dashed line marks the proteome-wide average. Error bars span the Benjamini-Hochberg critical interval around the null expectation, scaled per residue, such that residues whose observed proportion falls outside the error bars are significantly enriched (red) or depleted (blue) at adjusted *p* < 0.05. **(E)** Pearson correlation between mistranslation-generated and genetically-encoded alanine substitution effects on protein thermal stability for selected residues across four proteins. Error bars represent the standard deviation. Dashed line indicates the diagonal.

Across 44 mistranslating tRNA strains and six biological replicates, we quantified thermal stability impact of 52,300 alanine substitutions across 1,997 proteins, representing 61% of the soluble yeast proteome (**Figure 1B**). The distribution of alanine substitutions quantified across different amino acids was representative of the yeast proteome (Figure S2A). Per protein, the number of substitutions ranged from one to over 500, with a median of seven substitutions measured per protein. Considering only mass spectrometry-detectable peptides, our alanine scan reached more than 25% coverage for 366 proteins and more than 50% coverage for 55 proteins. For the protein with the highest coverage, Sod1, we quantified the impact of alanine substitutions at 80% of all detectable residues (103 residues out of 129 detectable). The coverage observed per protein was largely driven by protein abundance after lysis in non-denaturing conditions. Proteins with the highest coverage tended to be cytoplasmic and involved in translation and metabolism, while lower coverage was observed for nuclear and membrane associated proteins, as well as proteins involved in DNA metabolism and transport (Figure S2B-D). Alanine substitutions were measured across all secondary structure classes with a slight enrichment in β-strands and turns relative to all observable residues (Figure S2E; χ^2^ = 606.05, *p <* 2.2×10^-16^). There was no difference in coverage between essential and non-essential proteins (Figure S2F), highlighting the advantage of using mistranslation to generate variants across all expressed proteins.

Next, we assessed the reproducibility of the thermal stability measurements. Wild-type peptide-level Rs measurements were highly reproducible across all six PISA replicates (Figure S3A; median Pearson *r* = 0.96). Between different tRNA-expressing strains, Rs values for all measured peptides also agreed (Figure S3B; median inter-strain Pearson correlation *r* = 0.94), suggesting minimal tRNA-specific effects on the background proteome. Furthermore, where alanine substitutions were measured in different tRNA-expressing strains (i.e. engineered tRNAs with anticodons that decode the same codons), the Rs of the alanine-substituted peptides strongly agreed (Figure S3C; Pearson *r* = 0.89) demonstrating the measured stability impacts are reproducible across independent experiments.

Because protein variants are generated by stochastic alanine mis-incorporation during translation, both wild-type and alanine-substituted proteins occur in the same cell. Therefore, to determine the impact of each alanine substitution, we compared the Rs of the alanine-substituted peptide to the Rs of its wild-type counterpart. As these are peptide-level measurements and the lysate contains a collection of alanine-substituted variants for each protein, each peptide Rs reflects the average stability of all protein molecules carrying the wild-type or alanine substitution at that position. To identify alanine substitutions that significantly alter thermal stability, we applied a linear model to each substituted position to identify sites where Rs values significantly differed between the wild-type and alanine substituted peptide. We defined the effect size as ΔRs (Rs_Sub_ - Rs_WT_) and considered substitutions with |ΔRs| > 1.5 and adjusted *p*-value ≤ 0.05 as significantly altering protein thermal stability. We defined substitutions with positive ΔRs as stabilizing and those with negative ΔRs as destabilizing. In the context of this assay, these terms describe whether more or less of the alanine substituted protein remained soluble after heat treatment relative to wild-type protein. Because the assay is performed in lysate, changes in relative stability could reflect changes in intrinsic conformational stability or could arise from altered interactions with other cellular components (e.g. complex assembly, cofactor binding, or other protein-protein interactions) that affect the thermal stability of each protein in context.

Across all 52,300 quantified alanine substitutions, ΔRs values were broadly distributed (**Figure 1C**), with 3,770 destabilizing substitutions (7%) and 1,606 stabilizing substitutions (3%). The data for all quantified sites can be explored through an interactive dashboard, which displays substitutions individually as well as mapped onto protein structures (https://yeast-ala-scanning.gs.washington.edu). Comparison to a binomial null model revealed destabilizing substitutions were enriched at bulky hydrophobic and aromatic residues (Tyr, Phe, Leu, Ile) as well as glycine and proline, whereas small polar and acidic residues had fewer destabilizing substitutions than average (**Figure 1D**). Stabilizing substitutions showed fewer residue specific differences, with substitutions at tyrosine being significantly enriched and substitutions at aspartic acid residues being significantly depleted (**Figure 1D**).

To validate that ΔRs values of alanine substitutions created by mistranslation reflect the impact of genetically encoded alanine mutations, we individually cloned 16 alanine substitutions across four different proteins spanning a range of effects (eight strongly destabilizing, three moderately destabilizing, one with no significant impact, and four stabilizing) and measured their thermal stability using PISA and a targeted mass spectrometry assay. The ΔRs values measured by the two approaches strongly agreed (**Figure 1E**; Pearson *r* = 0.95, *p* = 1.2×10^-8^). Thus, despite the proteome-wide perturbation caused by mistranslation and the averaging of each peptide measurement over substitutions elsewhere in the protein molecule, mistranslation-based ΔRs values recapitulate the effects of single alanine substitutions encoded in an otherwise wild-type background.

### Impactful alanine substitutions are concentrated at buried residues

As structural context can shape how a substitution affects protein stability, we tested if alanine substitutions that altered protein stability were enriched in a particular secondary structure element or at buried positions. Both destabilizing and stabilizing alanine substitutions were significantly more abundant than expected in β-strands and less abundant in random coil regions, while destabilizing substitutions were less abundant in helices (**Figure 2A**). Stabilizing and destabilizing substitutions also occurred at sites with significantly lower solvent accessibility compared to substitutions with no stability impact (**Figure 2B**). Because β-strands tend to lie in more buried regions of folded proteins (*20*), these two features are not independent. To disentangle their contributions, we fit two logistic regressions, one modeling the probability that an alanine substitution is destabilizing and one modeling the probability that it is stabilizing, each with secondary structure and solvent accessibility as joint predictors (Figure S4). Indeed, solvent accessibility accounted for the β-strand signal, which was no longer significant in either model. Further, when considering solvent accessibility, destabilizing substitutions remained less abundant in helices but were more abundant in turns.

**Figure 2.**
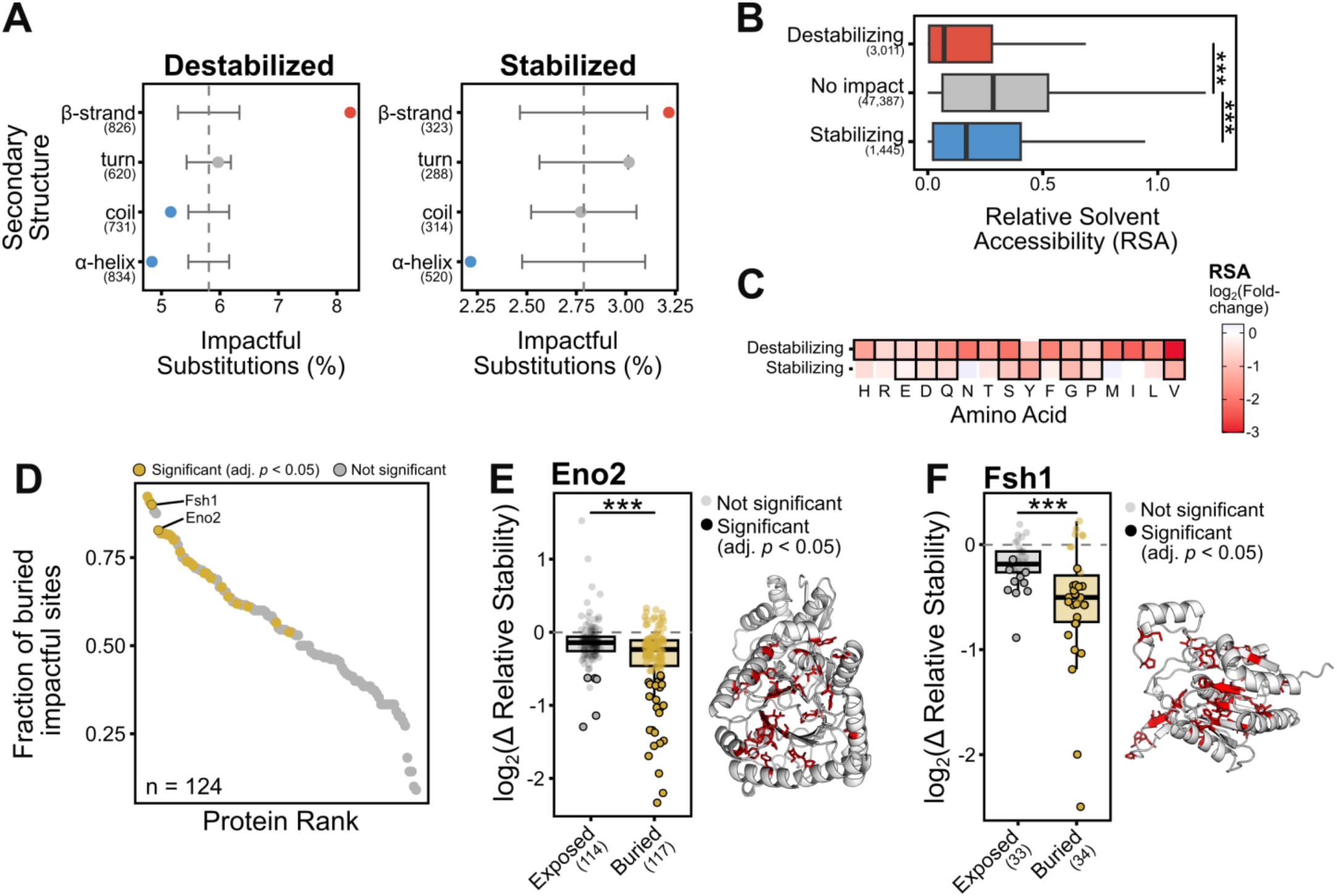
Solvent accessibility shapes the thermal stability impact of alanine substitutions. **(A)** Enrichment of destabilizing (left) and stabilizing (right) alanine substitutions by secondary structure category. Points show the proportion of substitutions in each category that significantly altered thermal stability and error bars show the range of hit rates consistent with the null expectation at the Benjamini-Hochberg significance threshold derived from a binomial simulation. The dashed line marks the background rate of impactful substitutions across all categories combined. Red and blue points are significantly enriched or depleted, respectively (adjusted *p* < 0.05). Numbers below each secondary structure category represent the total number of measured substitutions in that category. **(B)** Relative solvent accessibility at destabilizing, not-significant and stabilizing substitution sites. Boxplots show median and interquartile range. Whiskers extend to 1.5x IQR. Wilcoxon rank-sum test *** *p*-value < 0.001. Numbers in brackets indicate the number of measured substitutions in each category. **(C)** Change in relative solvent accessibility for destabilizing and stabilizing alanine substitutions relative to non-significant substitutions shown separately for each wild-type amino acid. Black outline denotes amino acids with significant change in relative solvent accessibility relative to non-significant substitutions at that specific residue (adjusted *p*-value < 0.05). **(D)** Proteins ranked by the fraction of impactful (stabilizing and destabilizing) substitutions occurring at buried positions. Gold points represent proteins with significantly lower ΔRs at buried sites relative to exposed sites (adjusted *p*-value < 0.05). Data was filtered to only include proteins with at least 10 impactful substitutions. **(E, F)** Impact of alanine substitutions at exposed versus buried residues in Eno2 (E) and Fsh1 (F). Left, boxplots represent the log_2_(ΔRs) for alanine substitutions at exposed and buried residues. Buried residues are defined as relative solvent accessibility less than 0.1. Solid points outlined in black represent statistically impactful alanine substitutions (adjusted *p*-value < 0.05). Right, all statistically significant destabilizing alanine substitutions (red) mapped onto the AlphaFold structure of the corresponding protein.

Given that solvent accessibility is the dominant structural correlate, we asked whether this effect held for all amino acids. For every measured amino acid except tyrosine, residues where alanine substitution was destabilizing were more buried, with hydrophobic residues showing the strongest association between burial and destabilization (**Figure 2C**). For charged and polar residues, as well as valine, proline and glycine, stabilizing alanine substitution were also more likely to be buried. These results suggest solvent accessibility is a near universal correlate of destabilizing alanine substitutions whereas stabilizing substitutions are more likely to be buried at a subset of amino acids.

The contribution of buried residues to stability varies across proteins. Ranking proteins by the fraction of alanine substitutions that alter protein stability at buried positions (**Figure 2D**) highlighted a subset of proteins, such as enolase II (Eno2; **Figure 2E**) and lysophospholipase (Fsh1; **Figure 2F**), where the majority of impactful substitutions occurred at buried residues. These sites were predominantly hydrophobic core residues, where alanine substitution likely destabilizes the fold by disrupting side-chain packing.

Interestingly, destabilizing substitutions were enriched in turns after accounting for solvent accessibility. Unlike helices and strands, turns are tightly constrained and often depend on specific residues at specific positions (*21*). Proline and glycine play distinct roles in turns. The proline ring constrains its dihedral angles while the lack of side chain on glycine accommodates conformations that other residues cannot adopt. Therefore, we asked if the elevated abundance of destabilizing substitutions in turns was driven by substitutions at glycine and proline residues. Alanine substitutions at glycine and proline residues were significantly more likely to be destabilizing than substitutions at other residues, both overall and within turns specifically (Figure S5A). Alanine substitution at proline or glycine residues increased the odds of a destabilizing effect by 58% in turns, compared to a 20% increase at random coil positions and no significant increase within strands or helices (Figure S5B). Other residues in turns were not enriched in destabilizing substitutions, indicating that the turn effect likely reflects the loss of the conformational roles specific to proline and glycine.

### Destabilizing alanine substitutions occur at conserved positions and interface hotspots

Residues important for protein folding and function are generally under stronger purifying selection than sites where substitutions are tolerated (*22*). We therefore asked if alanine substitutions that impact protein thermal stability preferentially occur at more evolutionarily constrained sites. We compared SIFT scores, which predict the tolerance of a given position to substitution based on sequence conservation across homologs (*9*), between impactful and non-impactful alanine substitutions. As predicted, destabilizing substitutions occurred at residues with significantly lower SIFT scores than either non-impactful or stabilizing substitutions (**Figure 3A**). Stabilizing substitutions also occurred at residues with modestly lower SIFT scores than non-impactful substitutions, though this effect was small (Wilcoxon rank sum *p* = 0.02).

**Figure 3.**
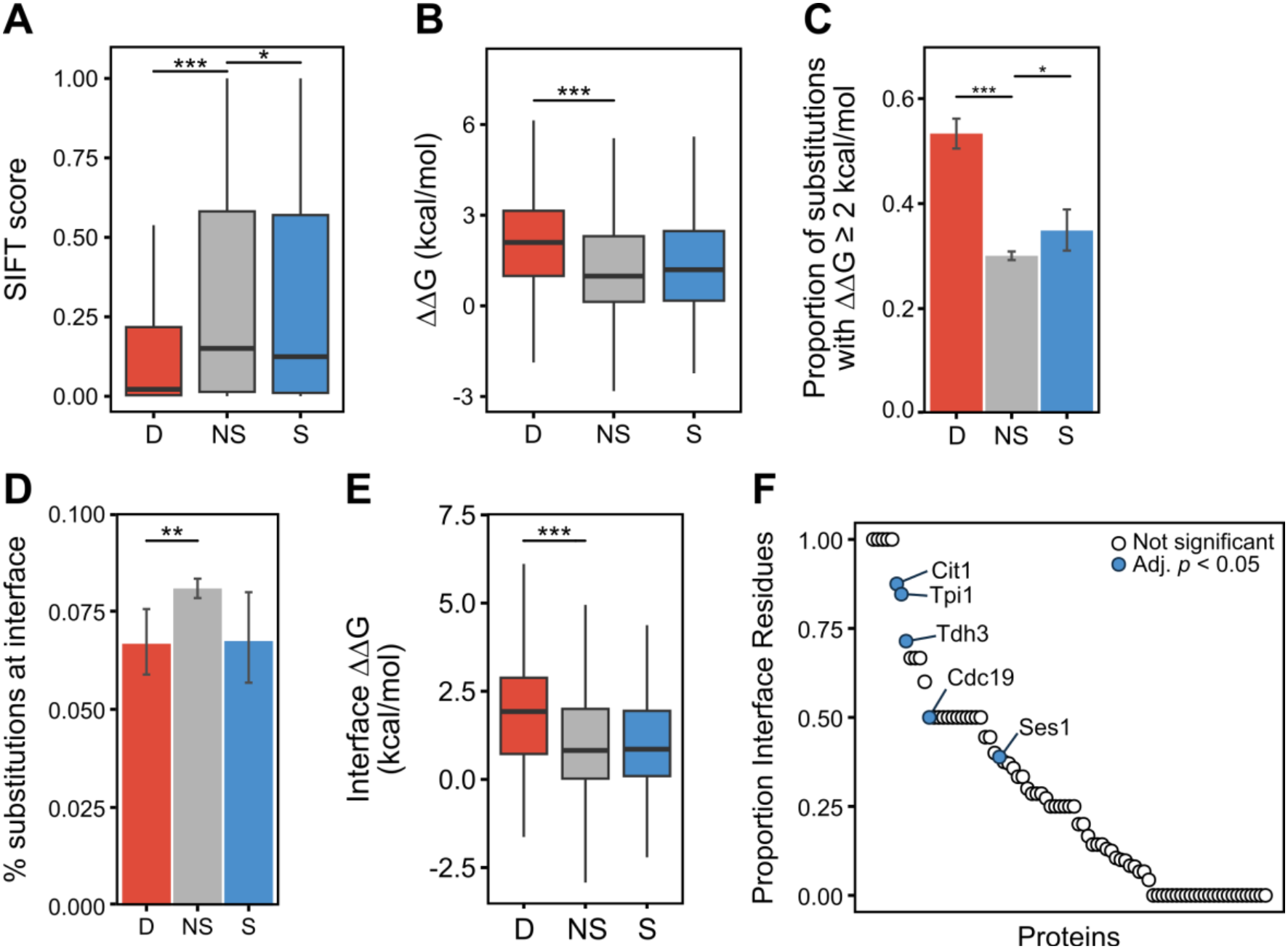
Destabilizing substitutions are enriched at conserved and interface residues. **(A)** SIFT conservation scores for alanine substituted positions, grouped by impact (D, destabilizing; NS, non-impactful; S, stabilizing). Wilcoxon rank-sum test, * *p* < 0.05, *** *p* < 0.001. **(B)** FoldX-predicted ΔΔG for alanine substitution calculated from experimental PDB structures grouped as in (A). Wilcoxon rank-sum test, *** *p* < 0.001. **(C)** Proportion of alanine substitutions with predicted ΔΔG greater than 2 kcal/mol calculated by FoldX. Fisher’s exact test, * *p* < 0.05, *** *p* < 0.001. **(D)** Proportion of alanine substitutions at protein-protein interfaces. Interface annotations from the mutfunc database. Fisher’s exact test, ** *p* < 0.01. **(E)** FoldX-predicted ΔΔG of alanine substitution at protein-protein interfaces from experimental PDB structures grouped as in (A). Wilcoxon rank-sum test, *** *p* < 0.001. **(F)** Per-protein proportion of destabilizing alanine substitutions located at homomultimeric protein interface residues (derived from PDB and AlphaFoldMultimer structures), ranked highest to lowest across all proteins tested (n = 100). Each point represents one protein, filled points indicate a statistically significant enrichment of destabilizing hits at the interface (Fisher’s exact test, Benjamini-Hochberg corrected *p* < 0.05).

To assess folding stability independently of evolutionary conservation, we used FoldX (*23*, *24*) to predict the change in folding free energy (ΔΔG) for each alanine substitution. Destabilizing alanine substitutions had significantly larger predicted ΔΔG values compared to non-impactful or stabilizing substitutions (**Figure 3B**) and were more likely to exceed 2 kcal/mol (**Figure 3C**), consistent with loss of side chains that stabilize the native fold. In contrast, stabilizing alanine substitutions showed no significant difference in ΔΔG values compared to non-impactful substitutions. Therefore, destabilizing substitutions carry the structural and evolutionary signature expected of residues that play important roles in protein folding, whereas stabilizing substitutions lack a common signature, suggesting that they arise though mechanisms other than direct effects on folding energy.

Conserved residues also mediate interactions with binding partners, so substitutions at protein-protein interfaces could alter thermal stability by disrupting complex assembly rather than intrinsic folding. However, both stabilizing and destabilizing substitutions were significantly less abundant at interfaces annotated in the mutfunc database (*24*) than substitutions which did not affect protein stability (**Figure 3D**). Despite this, destabilizing substitutions that did occur at interfaces had higher predicted interface ΔΔG than non-impactful or stabilizing substitutions (**Figure 3E**), indicating that interface destabilization is concentrated at a small number of residues that contribute disproportionately to binding energy.

For some homomultimeric proteins, stability depends on complex assembly, so disrupting the interface should destabilize the protein. To identify such proteins and the interface residues that drive their assembly, we compiled homomultimeric proteins from literature-curated UniProt subunit annotations and defined interface residues from solved oligomeric structures in the Protein Database (PDB) or, for homodimers lacking solved structures, from AlphaFold-Multimer models (*25*). We then tested each protein for interface enrichment of destabilizing substitutions, using both a categorical measure of impact and direct comparison of ΔRs values between interface and non-interface residues. Of 100 homomultimeric proteins with structural data and at least 10 quantified alanine substitutions (**Figure 3F**), five showed significant interface enrichment including Cit1, Tpi1 and Tdh3. The strongest was triosephosphate isomerase (Tpi1) with 11 out of 13 destabilizing substitutions occurring at interface residues (Fisher’s exact test, adjusted *p* = 1.78 × 10^-3^) and a nearly five-fold larger effect size at interface than non-interface residues.

Similarly, Cit1 and Tdh3 were significantly enriched for destabilizing substitutions at interface residues with 7 out of 8 and 10 out of 14 destabilizing substitutions occurring at interfaces for Cit1 and Tdh3, respectively. Interestingly, the interface residues that destabilize Cit1 when substituted to alanine sit spatially adjacent to S462 which is phosphorylated to regulate Cit1 dimerization and catalytic activity (*26*) suggesting that this region of the interface regulates assembly.

### Destabilizing alanine substitutions in Tpi1 map to known dimer interface and active site residues

As there is extensive prior mutagenesis data for Tpi1, we asked whether the destabilizing substitutions at its dimer interface correspond to residues known to contribute to the interaction. Tpi1 is an obligate homodimer and central glycolytic enzyme with direct links to human disease (*27*). We quantified alanine substitutions at 116 residues in Tpi1, of which 42 impacted thermal stability (adjusted *p*-value ≤ 0.05). Additionally, we validated four of these alanine substitutions by genetically encoding the mutation in an otherwise wild-type yeast strain (**Figure 1E**). Mapped onto the Tpi1 dimer, destabilizing alanine substitutions clustered into two spatially distinct regions. One cluster included residues in loop 3, which forms the primary dimer interface, and a second involved C-terminal residues in β8 and loop 8 near the active site (**Figure 4A**).

**Figure 4.**
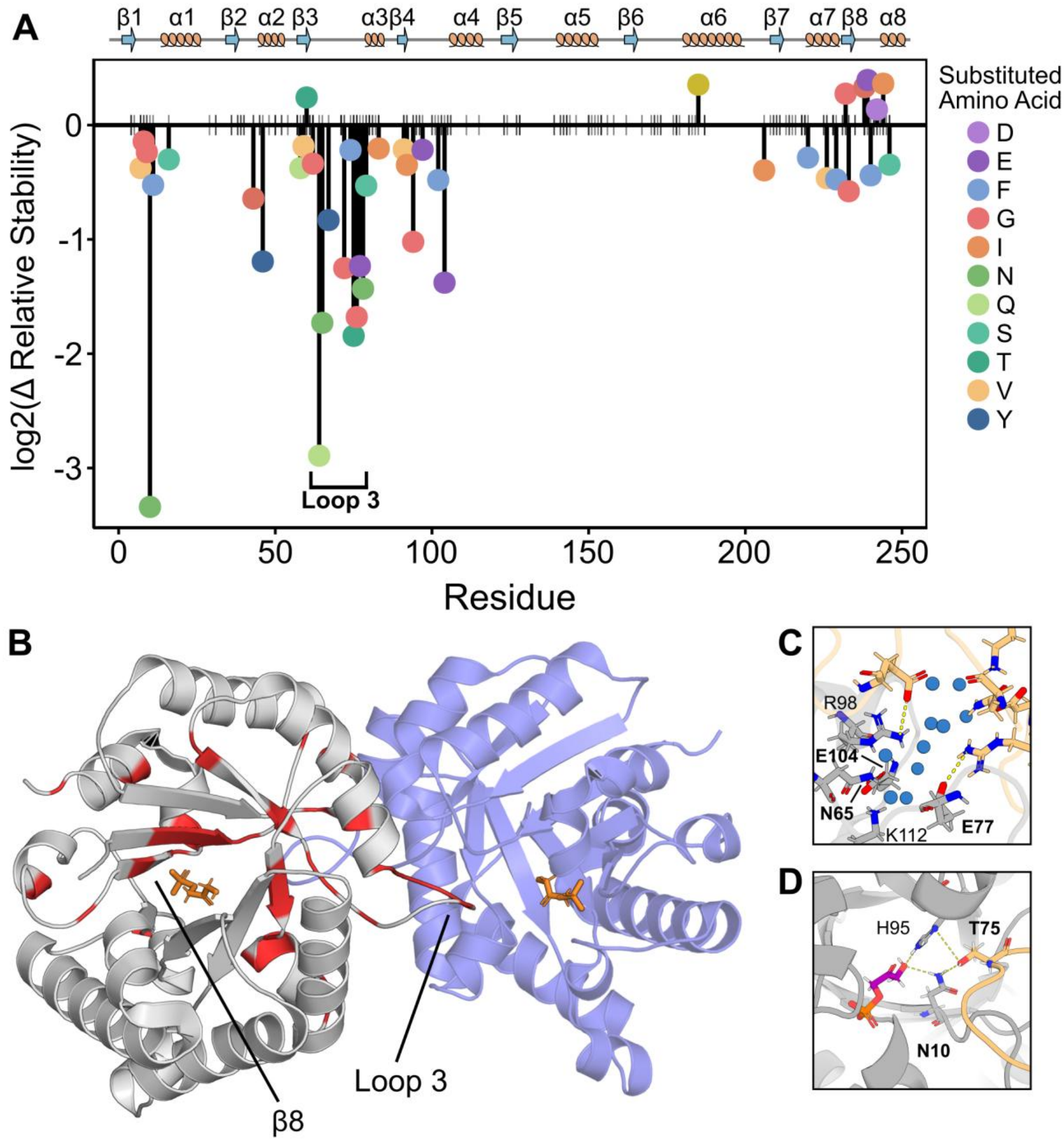
Thermally destabilizing alanine substitutions in Tpi1 reveal functionally important residues at the dimer interface and active site. **(A)** Lollipop plot showing the effect of alanine substitutions on Tpi1 thermal stability. Significantly impactful substitutions (adjusted *p*-value ≤ 0.05) are shown as colored circles, with color indicating the substituted amino acid identity. Tick marks on the zero line indicate all measured positions. Secondary structure elements, as annotated by Olivares-Illana *et al.* (*27*), are shown above. **(B)** Structure of the Tpi1 dimer (PDB: 1NEY; (*37*)) with destabilizing alanine substitutions (adjusted *p*-value ≤ 0.05) colored red. Loop 3 and β8 are indicated. The substrate dihydroxyacetone phosphate is shown in orange. **(C)** Zoomed inset showing the conserved water-mediated network at the dimer interface with key residues N65, E77, R98, E104 and K112 shown as sticks and bridging water molecules shown as blue spheres. Hydrogen bonds between residues are shown as yellow dashed lines. Bold residues indicate sites that lead to destabilization when substituted to alanine. **(D)** Zoomed inset showing the active site, with T75 from the opposing monomer hydrogen bonding with the catalytic N10 and H95 residues. Hydrogen bonds between residues are shown as yellow dashed lines. Bold residues indicate sites that lead to destabilization when substituted to alanine.

The loop 3 cluster encompasses nine residues (Q64, N65, Y67, G72, T75, G76, E77, N78 and S79) which, when substituted to alanine, destabilize Tpi1 between 1.4 to 7.5-fold, likely by disrupting the dimer interface. Loop 3 forms the primary contact surface between Tpi1 monomers (**Figure 4B**) and several of these residues have well characterized roles at the interface (*27*). For example, N65 and E77 belong to a conserved water-mediated network, along with E104 in loop 4 which was more than 2-fold destabilizing upon alanine substitution, bridging the two subunits (**Figure 4C**; (*28*)). Notably, E104D is the most common TPI deficiency causing mutation in humans and impairs dimer assembly (*29–31*). At the tip of loop 3, T75 reaches into the active site of the opposing monomer and hydrogen bonds with the catalytic N10 to maintain active site conformation (**Figure 4D**). Immediately adjacent, G76 adopts backbone dihedral angles only accessible to glycine to correctly orient T75. Substitution of T75, G76 or N10 to alanine substantially destabilizes Tpi1 in our assay (3.6-, 3.2- and 10.1-fold, respectively), with N10 representing the largest destabilization effect observed across all Tpi1 residues. Consistent with this, mutation of both T75 and G76 results in monomeric Tpi1 (*32*) and mutations at T75 alone decrease enzyme activity at high temperatures (*33*). Interestingly, our group has previously found that phosphorylation of S79 also destabilizes Tpi1 (*19*) suggesting that this region could be important for regulating Tpi1 activity through its dimerization.

The second cluster spans β8 and loop 8, a region that maintains the structural integrity of the active site. β8 packs directly against β1, which harbors the catalytic residues N10 and K12, while loop 8 forms a highly conserved phosphate binding pocket (*34*). Substrate binding stabilizes the closed dimer state of Tpi1 (*35*). Alanine substitutions at V226, F229 and G233 likely perturb the active site, preventing substrate-induced protein stabilization and lowering thermal stability in our assay. Homologous residues in this region are functionally immutable across Tpi1 orthologs (*36*). Interestingly, we also identify five substitutions that modestly increase Tpi1 stability in this region, further suggesting that the C-terminus modulates substrate association. Together, these two clusters of destabilizing alanine substitutions in Tpi1 highlight key residues involved in dimerization and active site integrity, demonstrating that our proteome-wide measurements resolve functionally important residues within individual proteins.

### Alanine scanning reveals interface residues required for GAPDH assembly

Glyceraldehyde-3-phosphate dehydrogenase (GAPDH, Tdh3 in yeast) also showed enrichment of destabilizing substitutions at interface residues. As with Tpi1, these substitutions clustered across the linear Tdh3 sequence (**Figure 5A**) and mapped to a single β-sheet on one face of the monomer (**Figure 5B**), which forms the P-axis interface between two Tdh3 monomers in the tetrameric structure. We hypothesized that these residues are essential for Tdh3 tetramer assembly and selected three strongly destabilizing alanine substitutions (V176A, I204A and F231A), one mildly destabilizing substitution (T275A) and one substitution with no significant impact as a control (E255A) to investigate further. We confirmed that genetically encoding and expressing these variants in a wild-type yeast strain reproduced the thermal stability effects observed in the high-throughput mistranslation-based assay using two orthogonal methods, a targeted mass spectrometry assay (**Figure 1E**) and a western blot of FLAG-tagged Tdh3 variants (**Figure 5C**).

**Figure 5.**
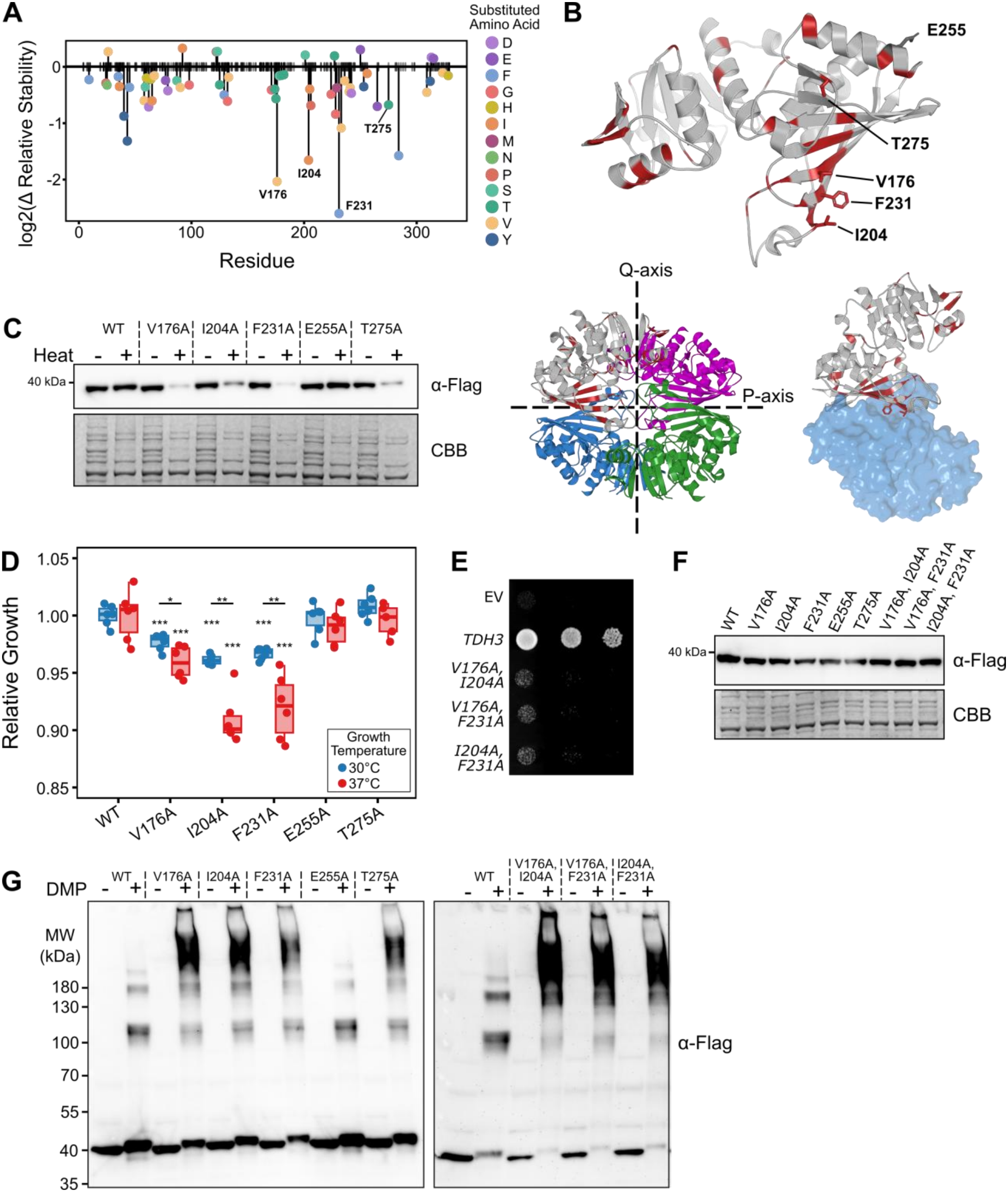
Thermally destabilizing alanine substitutions in GAPDH uncovers residues important for tetramer assembly. **(A)** Lollipop plot showing the effect of alanine substitutions on GAPDH (Tdh3) thermal stability. Significantly impactful substitutions (adjust *p*-value ≤ 0.05) are shown as colored circles, with color indicating the substituted amino acid identity. Tick marks on the zero line indicate all measured positions. **(B)** Structural mapping of destabilizing alanine substitutions (adjust *p* ≤ 0.05) onto Tdh3 structure (PDB: 4IQ8; (*38*)). *Top*, Destabilizing alanine substitutions are mapped onto a single Tdh3 monomer. Residues selected for further experiments are highlighted. *Bottom left,* The Tdh3 homotetramer is shown with destabilizing alanine substitutions mapped onto one protomer. *Bottom right,* Tdh3 dimer with P-axis interface is shown with destabilizing alanine substitutions mapped onto one protomer shown as a cartoon structure and the adjacent protomer shown as a surface. **(C)** PISA thermal stability assay for FLAG-tagged Tdh3 variants. Lysate from wild-type yeast expressing either wild-type FLAG-tagged Tdh3 or a single FLAG-tagged Tdh3 variant was left untreated (-) or exposed to a temperature gradient (+). Soluble protein after treatment was separated on an SDS-PAGE gel and probed with anti-FLAG antibody (top). Coomassie brilliant blue stained gel (CBB, bottom) serves as a loading control. **(D)** Growth of *tdh2Δtdh3Δ* yeast strain expressing either wild-type Tdh3 or a single variant. Strains were grown in a plate reader for 24 hrs and OD_600_ was measured every 15 min. Doubling time was calculated from the growth curves. Points show growth relative to the wild-type expressing strain grown at 30°C (blue) and 37°C (red) based on doubling time. Stars above each boxplot indicate statistical comparison to the wild-type strain at the respective growth temperature while stars between boxplots of different temperatures indicate statistical comparison within strains grown at different temperatures (*t-*test; * *p* < 0.05, ** *p* < 0.01; *** *p* < 0.001). Comparisons that were not significant are not shown. **(E)** Viability of Tdh3 double mutant combinations. A *tdh2Δtdh3Δ* yeast strain expressing wild-type Tdh3 on a *URA3* plasmid and either an empty vector (EV), wild-type Tdh3 or one of the double mutants on a *LEU2* plasmid were plated in 10-fold serial dilutions on 5-FOA to select against the *URA3* plasmid and grown for 2 days at 30°C. **(F)** Steady-state protein levels of Tdh3 variants. Wild-type yeast expressing FLAG-tagged wild-type or variant Tdh3 were lysed by bead beating and total protein was separated by SDS-PAGE and probed with anti-FLAG antibody (top). Coomassie-stained gel (bottom) serves as a loading control. **(G)** Assessing Tdh3 oligomerization by chemical crosslinking. Soluble lysates from cells expressing FLAG-tagged wild-type or variant Tdh3 were treated with dimethyl pimelimidate (DMP; +) or left untreated (-) for 30 min at room temperature, quenched, separated by SDS-PAGE and probed with anti-FLAG antibody.

Next, we expressed these variants in a strain deleted for the two main GAPDH genes, *TDH3* and its paralog *TDH2*. As GAPDH is essential and tetramer assembly is required for catalysis, variants that impair assembly should slow growth. Indeed, the three strongly destabilizing variants significantly slowed growth relative to a strain expressing wild-type *TDH3* and this effect was exacerbated at higher temperatures (**Figure 5D**). Neither the mildly destabilizing variant (T275A) nor the non-impactful control (E255A) showed a significant growth defect.

As the growth defects from individual destabilizing substitutions were modest, we hypothesized that combining substitutions might further impair tetramer assembly. In agreement with this, yeast strains expressing combinations of the three strongly destabilizing substitutions were not viable in the *tdh3Δtdh2Δ* background (**Figure 5E**). We confirmed that these mutants were expressed at comparable levels to wild-type (**Figure 5F**), suggesting that their failure to complement reflects a specific defect in Tdh3 function or assembly rather than general protein instability or degradation.

To directly test if these substitutions affect Tdh3 tetramer assembly, we treated yeast lysate expressing either FLAG-tagged wild-type Tdh3 or one of the five mutants with a chemical crosslinker and resolved the crosslinked products on a denaturing SDS-PAGE gel (**Figure 5G**). After crosslinking, wild-type Tdh3 and the non-impactful E255A variant resolved into a discrete ladder, consistent with monomer, dimer and tetramer species. The destabilizing variants, including T275A, retained a weaker version of this ladder but also produced a diffuse, high-molecular weight smear, likely reflecting aggregated or otherwise mis-assembled higher-order complexes. Smear intensity was similar across the single mutants, but was greater in the double mutants, consistent with their more severe impact on growth. Taken together, our results support a model where these interface residues are required for proper Tdh3 tetramerization and function.

Further supporting this, we previously identified a phosphorylation site directly adjacent to this patch (S201) that similarly destabilizes Tdh3 (*19*) suggesting this phosphosite could regulate Tdh3 assembly and activity.

### Proteome-wide alanine scanning in yeast prioritizes potentially pathogenic variants in human homologs

Next, we investigated if residues identified as important for protein stability in our yeast-based assay are similarly important in human disease-associated proteins. We aligned yeast and human orthologs, identified the corresponding human residues, and compared our measured thermal stability effects against ClinVar classifications and AlphaMissense pathogenicity scores at the homologous sites. Positions where alanine substitutions altered stability were significantly enriched for pathogenic and likely pathogenic ClinVar variants compared to positions where alanine substitution had no detectable impact (χ^2^ test *p* < 2.2×10^-16^; **Figure 6A**). Variants classified as pathogenic or likely pathogenic had larger-magnitude ΔRs for the corresponding alanine substitution than variants of uncertain significance or benign classifications (Kruskal-Wallis test *p* < 2.2×10^-16^; **Figure 6B**). Similarly, residues where alanine substitutions were stabilizing or destabilizing scored as significantly more pathogenic in the human protein by AlphaMissense than substitutions with no detectable stability impact (Kruskal-Wallis test *p* < 2.2×10^-16^; **Figure 6C**). Therefore, thermal stability measurements made in yeast can provide meaningful information about human disease-linked proteins.

**Figure 6.**
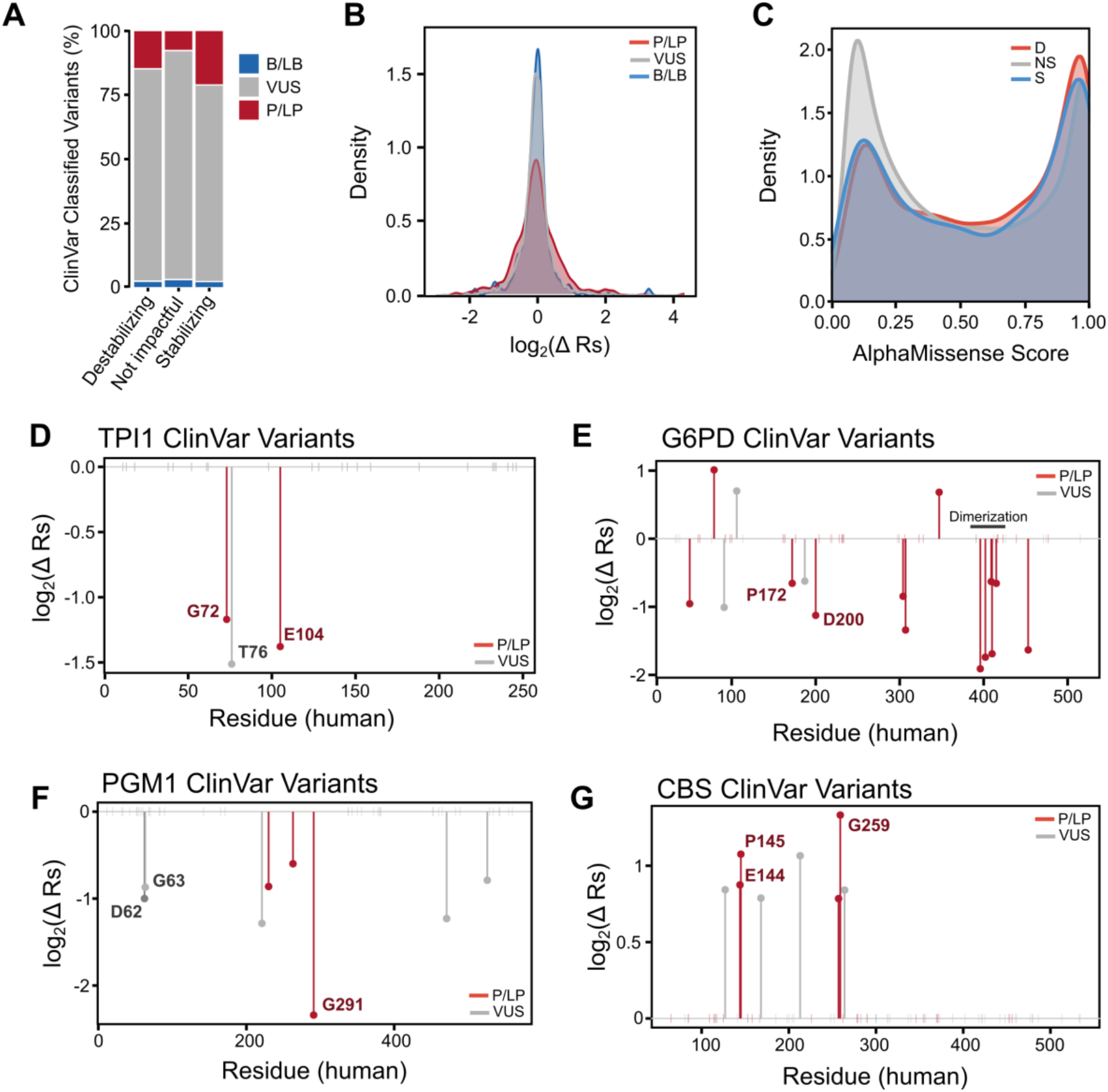
Thermal stability impacts in yeast recapitulate human ClinVar pathogenicity and identify candidate VUS that may affect protein function. **(A)** Percentage of ClinVar classified variants falling into benign/likely benign (B/LB), uncertain significance (VUS) or pathogenic/likely pathogenic (P/LP) grouped by thermal stability impact. **(B)** Density distribution of yeast alanine-substituted stability effects for ClinVar variants colored by classification (P/LP, red; VUS, grey; B/LB, blue). **(C)** Distribution of AlphaMissense pathogenicity scores with 0 being benign-like and 1 being pathogenic-like at human positions homologous to yeast residues, grouped by thermal stability impact. D, destabilizing (red); NS, not significant (grey) and S, stabilizing (blue). **(D-G)** Lollipop plot of yeast alanine substitution stability effects at homologous human residues for four example disease-related genes: TPI1 (D), G6PD (E), PGM1 (F) and CBS (G). Each point represents a human residue position with a ClinVar variant colored by classification. Positions without significant stability effects are shown as tick marks.

To illustrate this, we examined five well-covered proteins with disease-linked human orthologs. These included triosephosphate isomerase (TPI1/Tpi1 in yeast; glycolytic enzymopathy), glucose-6-phosphate dehydrogenase (G6PD/Zwf1 in yeast; common enzymopathy), glucokinase (GCK/Hxk1 in yeast; monogenic diabetes), cystathionine β-synthase (CBS/Cys4 in yeast; homocystinuria), and phosphoglucomutase 1 (PGM1/Pgm1 in yeast; congenital disorder of glycosylation). Across these five genes, 109 measured positions showed significant stability change upon alanine substitution. Of these, 33 corresponded to confidently classified pathogenic/likely pathogenic ClinVar variants and 19 are currently classified as variants of uncertain significance.

Among the destabilizing alanine substitutions identified in TPI1 and Zwf1/G6PD, several corresponded to residues harboring pathogenic variants or variants of uncertain significance in humans that mapped to the dimer interface, consistent with our assay’s ability to identify residues critical for protein-protein interactions. These include E104 and G73 in TPI1 (**Figure 6D**) and P396, T402, P409 and G410 in G6PD (**Figure 6E**). An additional variant of uncertain significance at the dimer interface of TPI1 (T76) was also destabilizing when substituted to alanine in our assay, suggesting it could be pathogenic. Further, no missense variants at this position are reported in gnomAD (*39*), consistent with a rare allele.

Another group of destabilizing alanine substitutions linked to pathogenic variants or variants of uncertain significance mapped to catalytic or substrate-binding residues in Zwf1/G6PD and PGM1. In G6PD, P172 and D200 are human pathogenic-variant positions adjacent to the residues that coordinate glucose-6-phosphate. The corresponding positions in yeast were destabilized upon alanine substitution. Deep mutational scanning of G6PD found that substitutions at these residues abolish catalytic activity (*40*). Similarly, in PGM1, G230, D263 and G291 are human pathogenic-variant positions near the substrate-binding site that, in yeast, were destabilizing upon alanine substitution (**Figure 6F**). Alanine substitution at G291 in the yeast ortholog of human PGM1 decreased thermal stability by more than four-fold, matching biophysical data for the disease-associated G291R variant (*41*). A fourth PGM1 residue, D62 in the phosphoserine loop that forms the catalytic active site, carries a conflicting ClinVar classification. Alanine substitution at D62 was destabilizing in our yeast assay, and the human D62H variant was found to be destabilizing in biophysical measurements (*41*), together suggesting D62H is pathogenic. Adjacent to D62, residue G63 carries a variant of uncertain significance. We identified the corresponding yeast position as destabilizing upon alanine substitution, suggesting this variant may be pathogenic.

In Cys4/CBS, alanine substitutions at residues linked to pathogenic variants increased thermal stability (**Figure 6G**), suggesting that stabilizing substitutions also identify residues important for protein structure and function. For example, pathogenic CBS variants E144K and G259S, both situated in highly conserved regions of the active-site and participate in binding the pyridoxal 5’-phosphate cofactor, are functionally null in a yeast complementation assay (*42*). We found that alanine substitutions at the homologous positions in yeast Cys4 were stabilizing. Further, alanine substitution at P145 shows an even stronger stabilizing effect and carries two ClinVar pathogenic/likely pathogenic variants. This residue lies within loop L145-148, one of the three loops that gate substrate access to the active site and must open for catalysis to proceed (*43*).

Interestingly, wild-type Cys4 has low thermal stability in our assay. The stabilization caused by the alanine substitutions could therefore reflect dissociation of the variant from an unstable tetramer into smaller, more soluble species or chaperone engagement of a partially misfolded protein. The latter is consistent with the established role of the proteostasis network in modulating steady-state levels of pathogenic CBS variants (*44*). Four additional residues in human CBS, I127, V168, E213 and I264, harbor variants of uncertain significance. We found that alanine substitutions at the homologous yeast positions were stabilizing, suggesting they may be pathogenic through a similar mechanism. Overall, these findings show that proteome-wide alanine scanning can help prioritize potentially pathogenic variants in human disease-associated proteins.

## DISCUSSION

Current approaches to determine the functional impact of protein variants cannot keep pace with the scale at which variants are identified. Here, we demonstrate that variants generated by mistranslation can be assayed with biochemical readouts coupled to quantitative mass spectrometry to measure the impact of tens of thousands of substitutions across thousands of proteins in a single experiment. Our screen revealed that most alanine substitutions did not measurably alter thermal stability, consistent with previous observations that proteins are mutationally robust with the majority of substitutions being either neutral or weakly destabilizing (*45–47*). Substitutions that altered thermal stability were enriched at hydrophobic and buried residues, where core packing substantially contributes to folded state stability (*48*). While most impactful substitutions were destabilizing, stabilizing substitutions were also prevalent in our assay. Destabilizing and stabilizing substitutions occurred in largely distinct sets of proteins, suggesting that they reflect different kinds of functionally important residues.

Destabilizing substitutions often had a clear structural basis, occurring within the hydrophobic core or at protein-protein interfaces. In the protein core, alanine substitution can be energetically costly because they remove packing contacts, reduce the burial of non-polar surfaces, and leave a cavity which destabilizes the protein in proportion to its volume (*49*, *50*). Indeed, destabilizing substitutions had a higher predicted ΔΔG than non-impactful or stabilizing substitutions. At interfaces, alanine substitutions remove side-chain interactions that hold subunits together, shifting the equilibrium away from a stably assembled complex towards a less stable monomer (*32*, *51*, *52*). While destabilizing substitutions were less frequent at interfaces than substitutions with no measurable impact, those that did occur were predicted to be more energetically costly than non-impactful substitutions. Binding energy tends to be concentrated at a small number of contact residues (*53*) and our data supports this with most interface positions contributing little and tolerating substitution, while few critical interface residues affect complex stability when substituted to alanine.

At the individual protein level, destabilizing substitutions mapped to both known and previously uncharacterized interface residues. In both Tpi1 and Zwf1, destabilizing substitutions fell at interface residues corresponding to positions mutated in human triosephosphate isomerase and glucose-6-phosphate dehydrogenase deficiency, respectively (*28*, *30*, *54*, *55*). In GAPDH, we uncovered previously uncharacterized interface residues important for tetramer assembly. The destabilizing substitutions clustered on one face of a β-sheet at the P-axis interface, which mediates association between two dimers of the GAPDH tetramer (*56*). Crosslinking confirmed that these substitutions affect tetramerization, providing an independent line of evidence that destabilization occurs through disrupting complex assembly. Individually, none of these substitutions dramatically impaired growth and each would have likely been scored as tolerated in a growth-based assay, yet in combination these substitutions did not support viability. Thermal stability measurements therefore reveal assembly defects that growth alone does not report.

Unlike destabilizing substitutions, stabilizing substitutions had no consistent structural basis. Their predicted effects on folding and binding were indistinguishable from substitutions with no impact. Proteins are not under selection to be maximally stable, and stability is often traded against the flexibility required for catalysis and ligand binding (*57–59*). Alanine substitutions could therefore increase stability by restricting conformational flexibility, as systematic alanine scanning of G protein-coupled receptors has shown (*60*, *61*). Stabilizing substitutions could also arise from changes in how a protein interacts with its cellular environment. Because subunits of a complex melt together in thermal proteome profiling (*62*), measured stability reflects assembly state as well as the free energy of the fold. Unassembled subunits can be held in soluble states by dedicated chaperones and assembly factors, as Atp11, Atp12 and mitochondrial Hsp70 do for the F1 subunits of ATP synthase (*63*, *64*), and alanine scanning of actin has shown that single substitutions can lock it in a chaperone bound state (*65*). The stabilizing substitutions we identify in the ATP synthase F1 subunits (Figure S6) and in actin (Figure S7) may reflect such a shift, leaving the protein soluble through the thermal challenge without the fold itself being more stable. As these substitutions were also enriched for pathogenic variants, their stabilizing effects may point to the mechanism by which those variants disrupt function.

The approach developed here could be expanded in several ways. Mistranslating tRNAs that mis-incorporate serine or leucine can be engineered through the same anticodon mutations (*66*, *67*) and mistranslating tRNAs function in other model organisms, including flies (*68*, *69*) and mammalian cells (*70*, *71*) allowing the approach to be extended beyond alanine-scanning towards proteome-wide mutational scanning in many different organisms. Many readouts of variant effects are also possible. Size-exclusion chromatography or affinity purification would report on complex assembly, activity-based probes could be used to investigate catalysis and adding cofactors or small molecules to a thermal stability assay, such as that demonstrated here, would identify sites that facilitate binding.

Our approach also has limitations. Substitutions are introduced stochastically at low frequency, so few are quantified for proteins of low abundance and variants that are insoluble, prone to aggregation or rapidly degraded are absent from our lysate-based assays. More sensitive mass spectrometry will extend variant coverage and readouts measuring solubility or turnover would capture the substitutions that were missed. Finally, because effects are measured at the peptide level, each wild-type measurement is an ensemble average over molecules that may carry substitutions elsewhere. However, this effect is minimized by the low frequency of mistranslation and the fact that only one substitution type occurs in each sample.

Overall, our work establishes proteome-wide alanine scanning and delivers a resource of measured effects for tens of thousands of substitutions. Within it, we identify residues that support protein stability and mediate protein-protein interactions, and we show that positions sensitive to substitution in yeast are enriched for pathogenic variants at the corresponding positions in human orthologs. Most missense variants in ClinVar remain of uncertain significance, and that number grows faster than functional studies can address it. Measured biophysical evidence, such as that presented here, offers a way to prioritize which of these variants to investigate further and indicates how they act rather than only identifying if they matter. Closing the gap will require variant effect maps measured across many protein phenotypes for entire proteomes and across different contexts, which approaches such as the one we present here make possible. By taking this approach, variants will not only become interpretable but also actionable.

## MATERIALS AND METHODS

### Yeast strains and growth

A list of strains used in this study can be found in Table S1. The haploid strains containing a centromeric *LEU2* plasmid expressing an inducible alanine tRNA variant were previously generated (*14*) in the parent strain CY8652 (*MATα his3Δ1 leu2Δ0 lys2Δ0 ura3Δ0 tTA*-URA3*) which contains the tet ‘off’ activator (tTA*) marked with *URA3* (*72*). The *tdh2Δtdh3Δ* strain was made by PCR amplifying the KanMX4 cassette from pFA6a-kanMX4 (*73*) using oligonucleotides oMB125/oMB126 (Table S2) containing 40 nucleotides homologous to the *TDH3* coding sequence. The PCR product was transformed into BY4742 to create MBY102. Transformants were selected on yeast peptone dextrose (YPD) medium containing 200 µg/mL G418. The correct insertion of the KanMX4 cassette was confirmed by PCR of genomic DNA using *TDH3* flanking oligonucleotide oMB127 and KanMX4 internal oligonucleotide oMB007. A centromeric *URA3* plasmid expressing *TDH3* was transformed into MBY102 and *TDH2* was then deleted by transforming the NatNT2 cassette amplified from pFA6a–natNT2 (*74*) using oligonucleotides oMB131/oMB132 to create MBY103. Transformants were selected on YPD medium containing 100 µg/mL nourseothricin (Jena Biosciences). The correct insertion of the NatNT2 cassette was confirmed by PCR of genomic DNA using oMB007/oMB135. Plasmids expressing a *tdh3* variant (Table S3) were transformed into MBY103 and the wild-type *TDH3 URA3* plasmid was lost by plating on synthetic complete medium containing 5-fluoroorotic acid.

All yeast transformations were carried out using the lithium-acetate method (*75*). Yeast strains were grown at 30°C in synthetic complete (SC) medium supplemented with nitrogenous bases and amino acids containing 2% glucose unless otherwise noted. To induce tRNA expression, doxycycline was added to a final concentration of 2 μg/mL. Overnight cultures were diluted to an OD_600_ between 0.01 and 0.1, depending on the strain, in media containing doxycycline and grown for 16 hours to an OD_600_ of ∼ 1.0 - 1.5. Cultures were chilled on ice for 10 minutes, centrifuged at 4,000 x g for 10 min at 4°C, washed once with 1x yeast nitrogen base and pellets were snap frozen in liquid nitrogen. For growth curves, overnight cultures were diluted in a 96-well plate to an OD_600_ of 0.1 in SC medium and incubated with agitation at 30°C or 37°C. Every 15 minutes, OD_600_ was measured using a BioTek Epoch 2 microplate spectrophotometer for 24 hours.

### DNA constructs

DNA constructs generated in this study are listed in Table S4. To create Tdh3 variants, a synthetic DNA construct containing the wild-type *TDH3* coding sequence was ordered (Integrated DNA Technologies) with its two endogenous *Bsa*I sites mutated to synonymous codons cloned in pUCIDT (Kan) Golden Gate (pMB071). The *tdh3-V176A* variant was generated by two-step mutagenic PCR with outside primer oMB110/oMB111 and inside primers oMB113/oMB114 with template pMB071. All other Tdh3 single alanine variants were generated by Q5 site directed mutagenesis using oligonucleotides listed in Table S2 with template pMB071. To create yeast expression vectors, the wild-type or alanine variant *TDH3* sequence was amplified with oMB110/oMB111 and assembled by *Bsa*I Golden Gate cloning into a centromeric expression vector using the yeast MoClo toolkit (*76*) with *TEF2* promoter, *ENO2* terminator and *LEU2* or *URA3* selectable marker. Flag-tagged constructs were similarly assembled by PCR amplifying either wild-type or variant *TDH3* with oMB110/oMB112.

To create Tpi1 variants, wild-type *TPI1* was amplified from genomic DNA using primers oMB138/oMB140. The PCR product was assembled by *Bsa*I Golden Gate cloning into a centromeric expression vector with *LEU2* selectable marker as above to generate pMB095. The *tpi1-E104A* variant was generated by two step mutagenic PCR on template pMB095 with inside primers oMB148/oMB150 and outside primers oMB138/oMB140. The PCR product was then assembled into the yeast expression vector as above. All other Tpi1 variants were generated by Q5 site directed mutagenesis using oligonucleotides listed in Table S2 with template pMB095. To create Cys4 variants, wild-type *CYS4* was amplified from genomic DNA using primers oMB164/oMB165. The PCR product was assembled by *Bsa*I Golden Gate cloning into a centromeric expression vector with *LEU2* selectable marker as above to generate pMB158. Variants were generated by Q5 site directed mutagenesis using oligonucleotides listed in Table S2 with template pMB158.

To create Pgk1 variants, wild-type *PGK1* was amplified from genomic DNA using primers oMB043/oMB044. The PCR product was assembled by *Bsa*I Golden Gate cloning into a centromeric expression vector with *LEU2* selectable marker as above to generate pMB022. Variants were generated by either two step PCR mutagenesis or Q5 site directed mutagenesis using the oligonucleotides listed in Table S2 with template pMB022.

### Proteome integral solubility assay

Yeast pellets were resuspended in non-denaturing lysis buffer (25 mM HEPES pH 7.5, 75 mM NaCl, 2 mM MgCl_2_) and lysed with 0.5 mm zirconia/silica beads for 4 cycles of bead beating for 1 minute followed by 1 minute rest on ice. Lysate was cleared by centrifugation at 21,000 x g for 10 minutes at 4°C. Protein concentration was determined by bicinchoninic acid assay (BCA; Pierce, ThermoFisher Scientific). Lysate was diluted to 2.5 mg/mL and proteome integral solubility assay (PISA) was carried out as described previously (*18*). Briefly, lysate was aliquoted into 11 strips of eight PCR tubes. All samples were initially equilibrated to 30°C for 5 minutes. Five replicate PCR strips were held at 30°C for an additional 5 minutes as a control and six replicate PCR strips were heated to various temperatures (45.5°C, 46.7°C, 48.2°C, 49.8°C, 51.2°C, 52.7°C, 54.3°C and 55.5°C). All samples were then cooled on ice for 5 minutes. For each PCR strip, an equal volume of lysate from all eight tubes were pooled. Lysates were then centrifuged at 18,000 x g for 60 minutes at 4°C. The soluble protein fraction was extracted and diluted 1:1 with denaturing lysis buffer (150 mM Tris pH 8.2, 8 M urea, 1 ng/μL bovine serum albumin). To ensure similar amounts of protein during sample preparation and measurement, the samples held at 30°C were diluted 1:1 again with an equal mixture of non-denaturing and denaturing lysis buffers.

### Proteomics sample preparation

Protein samples were reduced with 5 mM dithiothreitol (DTT) for 30 minutes at 55°C followed by alkylation with 15 mM iodoacetamide (IAA) for 30 minutes at room temperature in the dark. Alkylation was quenched with an additional 5 mM DTT at room temperature for 30 minutes. Lysates were then processed with a modified R2-P1 protocol (*77*) implemented on a KingFisher Flex (ThermoFisher) magnetic particle processing robot. Briefly, 100 μg of protein was combined with 200 μg of carboxylated paramagnetic beads (1:1 mix of hydrophilic and hydrophobic Sera-Mag SpeedBead Carboxylated-Modified, GE Life Sciences) and ethanol was added to 75%.

Proteins were washed four times in 80% ethanol before digestion in 50 mM triethylammonium bicarbonate containing 10 ng/μL LysC (Wako Chemicals) and 5 ng/μL trypsin (Promega) for 4 hours at 37°C. Samples with arginine to alanine substitutions were digested with only LysC. Digests were acidified to pH ∼ 2 with formic acid (FA) and dried down.

### Tandem mass tag labelling and desalting

Peptides were resuspended in 50% acetonitrile (ACN) at 2 mg/mL. In total, 30 μg of peptide were labelled in 185 mM EPPS pH 8.5, 40% ACN with 60 μg of TMT11plex (ThermoFisher Scientific) for 1.5 hours at room temperature. Labelling was quenched with 4% hydroxylamine for 1 hour at room temperature. Samples were then pooled and acidified to pH 2 with hydrochloric acid. Excess ACN was removed by vacuum centrifugation followed by desalting over a 50 mg Sep-Pak tC18 cartridge (Waters). Desalted labelled peptides were dried down.

### Peptide fractionation

Tandem mass tag-labelled peptides were fractionated by pentafluorophenyl reversed-phase fractionation (*78*) using a Waters XSelect HSS PFP 2.5 μm 2.1 x 150 mm column. Approximately 250 μg of labelled peptides were resuspended in 100 μL of buffer A (3% ACN, 0.1% TFA) and separated with buffer B (95% ACN, 0.1% TFA) over a 90-minute gradient at 300 µL/min.

Fractions were collected horizontally between 11 minutes and 59 minutes then collapsed vertically into 12 fractions before being dried down.

### Mass spectrometry data acquisition

Peptides were resuspended in 4% ACN, 4% FA and analyzed on an Orbitrap Eclipse Mass Spectrometer (ThermoFisher Scientific) equipped with an Easy1200 nanoLC system (ThermoFisher Scientific). Peptides were loaded onto a 100 μm ID x 3 cm precolumn packed with Reprosil C18 3 μm beads (Dr. Maisch GmbH) and separated by reverse-phase chromatography on a 100 μm ID x 30 cm analytical column packed with Reprosil C18 1.9 μm beads (Dr. Maisch GmbH) housed in a column heater set at 50°C using two buffers: (A) 0.1% FA in water and (B) 80% ACN in 0.1% FA in water at 450 nL/min flow rate.

For measurement of tandem mass tag-labelled samples, peptides were separated over a 180-minute gradient ramping from 10% to 48% B over 163 minutes and washing at 90% buffer B before re-equilibrating to 3%. Peptides were measured using data-dependent acquisition with an MS3-based method with real-time search and a 3 second cycle time. First, a full MS1 scan was recorded at 120,000 resolution with standard automatic gain control (AGC) target and automatic injection time (IT) from 375 to 1500 m/z in the Orbitrap. MS2 scans of the most intense precursors were recorded in the ion trap with collision induced dissociation (CID) fragmentation with 35% CID collision energy, 10 ms CID activation time, rapid ion trap scan rate, 0.4 m/z isolation window, standard AGC target and automatic IT. The online real-time search algorithm (*79*) was used to search spectra against a yeast FASTA database with static tandem mass tag modification on lysines and the peptide N-terminal (+229.1629 Da), static cysteine carbamidomethylation (+57.0215 Da), variable methionine oxidation (+15.9949 Da) and variable modification associated with each substitution caused by the mistranslating tRNA. The digestion enzyme was set as Trypsin/P, except for arginine to alanine samples where the enzyme was set to LysC, with a maximum of 2 missed cleavages and 2 variable modifications. MS2 scans that passed the default RTS thresholds were sent for MS3 quantification using the top 10 matching fragment ions, which were isolated using synchronous precursor selection (*80*) followed by higher-energy collisional dissociation (HCD) fragmentation and collected for an MS3 scan in the Orbitrap at 60,000 resolution, 55% normalized collision energy (NCE), maximum injection time of 120 ms, isolation window of 0.8 Da and AGC of 1e5. Dynamic exclusion was enabled to exclude fragmented precursors from repeated MS2 selection for 40 seconds.

For targeted measurements, peptides were separated over a 60-minute gradient ramping from 8% to 40% B over 43 minutes and washing at 90% buffer B before re-equilibrating to 3%. A full MS1 scan was recorded at 60,000 resolution with standard AGC target and 100 ms IT from 350 to 1050 m/z in the Orbitrap. Then a targeted MS2 scan was performed in the Orbitrap with HCD fragmentation at 50,000 resolution, 30% NCE HCD, 1.6 m/z isolation window, 300% AGC target and automatic IT at specific m/z depending on the variants being measured.

### Mass spectrometry data processing

Raw files were converted to mzML format using msconvert and MS/MS spectra were searched against the *S. cerevisiae* protein sequence database (downloaded from the Saccharomyces Genome Database (*81*) in 2014) using (v2019.01.02; (*82*)). The precursor mass tolerance was set to 20 ppm and fragment mass tolerance was set to 0.6 Da with 0.4 Da offset for data acquired in the linear ion trap. Trypsin/P was selected as the digestion enzyme with a maximum of 2 missed cleavage. Constant modifications of cystine carbamidomethylation (57.0215 Da) and TMT addition on peptide N-termini and lysine residue (229.1629 Da) were used in all searches.

Variable modifications included methionine oxidation (15.9949 Da) and substitution of specific residues to alanine depending on the sample. Search results were filtered with Percolator (v3.01)(*83*) to 1% false discovery rate at the PSM level. Alanine substitutions were localized using an in-house implementation of the Ascore algorithm (*84*). Alanine substituted sites with an Ascore ≥ 13 were considered confidently localized. Precursor quantity was determined by extracting MS3 TMT reporter ion intensities using IsobaricQuant (*85*).

Data analysis was performed using custom scripts in Rstudio (v2023.03.01) and R (v4.4.2). For each alanine mistranslated proteome, scan-level TMT reporter ion intensities were corrected for difference in sample loading by summing reporter ion intensities across each of the 11 TMT channels and applying correction factors to equalize summed intensity. The 30°C and temperature gradient channels were normalized separately. Scans with high variance (coefficient of variance in the top 1%) across the reporter ions were removed. Alanine substituted peptides that were not confidently localized (Ascore < 13) were also removed. Peptide level abundances were determined by summing the top 3 PSMs based on XCorr. The relative stability of each peptide was calculated by dividing each temperature gradient channel by two-times the mean of the 30°C channels after log transformation.

To determine alanine substitutions that altered protein thermal stability, the abundance of an alanine substituted peptide was compared to its corresponding wild-type peptide using a linear model with log-transformed abundance as the response variable and treatment (30°C or temperature gradient), peptide sequence (wild-type or alanine substituted) and their interaction as predictors. Sites with statistically significant interaction terms after Benjamini-Hochberg correction (adjusted *p*-value < 0.05) were considered to impact thermal stability. To ensure accurate matching between wild-type and alanine substituted peptide pairs, retention time of both peptides were aligned and pairs with retention time differences > 2 standard deviations from the mean for any substitution were removed.

For targeted mass spectrometry experiments, data was analyzed in Skyline (v24.1.0.414)(*86*). Chromatographic peaks were integrated using default settings and all peak boundaries were manually inspected. Peak area was extracted for each transition and peptide abundance was calculated as the sum of all transitions for that peptide. To account for technical variation between samples, peptide abundances were normalized using bovine serum albumin (BSA) which was spiked into each sample after thermal treatment and measured in the targeted assay. Relative stability of each peptide was calculated as above and statistical testing was performed using the linear model.

### Lysate crosslinking

Yeast pellets were resuspended in non-denaturing lysis buffer (25 mM EPPS pH 8.5, 75 mM NaCl) and lysed with 0.5 mm zirconia/silica beads for 4 cycles of bead beating for 1 minute followed by 1 minute rest on ice. Lysate was cleared by centrifugation at 21,000 x g for 10 minutes at 4°C. Protein concentration was determined by bicinchoninic acid assay (BCA; Pierce, ThermoFisher Scientific). Lysate was diluted to 0.5 mg/mL and crosslinked with 5 mM dimethyl pimelimidate dihydrochloride (MP Biomedicals) resuspended in 75 mM EPPS pH 8.5 for 30 min at room temperature with agitation. Crosslinking was quenched by the addition of 50 mM Tris pH 8.2 for 10 min at room temperature.

### Western blotting

Protein lysate was mixed with 4x NuPAGE LDS Sample Buffer (Invitrogen), heated for 5 min at 95°C and separated on 4-12% Bolt Bis-Tris SDS-PAGE gels (Invitrogen). Protein was transferred to PVDF membrane using a wet transfer system in 48 mM Tris, 40 mM glycine and 20% methanol for 1.5 hr at 90 V. The membrane was blotted with anti-Flag antibody (M2; Sigma-Aldrich) at a ratio of 1:5,000. Secondary antibody (anti-mouse IgG HRP; Promega) used at a ratio of 1:10,000 was detected using ECL Western Blotting Substrate (Pierce) and imaged on a ChemiDoc MP (Bio-Rad).

### Bioinformatic and statistical analyses

All data analysis was performed using custom scripts in Rstudio (v2023.03.1) and R (v4.4.2). To identify amino acids and secondary structure categories with higher or lower rates of impactful substitutions, Monte Carlo simulation was used. For each category, 10^5^ replicate datasets were drawn as *X ∼ Binomial(n_aa_,p)* where *n_aa_* is the number of measured sites in that category and p is the global hit rate for the hit type being tested. Empirical two-sided *p*-values were calculated as the proportion of simulated datasets whose hit rate deviated from the simulated mean by at least as much as the observed rate and were Benjamini-Hochberg corrected across categories separately for stabilizing and destabilizing substitutions.

Yeast protein abundance data was taken from Ho *et al.* (*87*) and localization data was obtained from Huh *et al.* (*88*). Gene ontology annotations and gene essentiality status was extracted from the Saccharomyces Genome Database (*81*). Secondary structure predictions were calculated with the DSSP algorithm (*89*) from the AlphaFold structures (*90*). SIFT scores, FoldX ΔΔG values and ΔΔG of protein-protein interfaces were taken from the mutfunc database (*24*).

For the homomultimer interface analysis, homomultimers were identified from Uniprot subunit structure annotations. Interface residues were defined as residues with any atom within 5 Å of an atom in another chain, using the highest-ranked experimental structure from the PDB or for homodimers without a solved structure, an AlphaFold-Multimer model (*25*). For each protein, enrichment of destabilizing substitutions at interface residues was tested by two-sided Fisher’s exact test and ΔRs values at interface and non-interface residues were compared by one-sided Wilcoxon rank-sum test. P-values were Benjamini-Hochberg corrected across proteins within each test.

For analysis of variants in homologous human proteins, yeast and human reference proteomes were retrieved from UniProt (proteomes UP000002311 for *S. cerevisiae* S288c and UP000005640 for *H. sapiens*) restricted to reviewed Swiss-Prot entries. Yeast-human ortholog pairs were taken from the Alliance of Genome Resources combined orthology file (database version 9.0.0, generated 5 April 2026). Only pairs passing the “stringent” filter were retained.

ClinVar variant classifications (*91*) were downloaded from the NCBI database (17 August 2026) and restricted to single nucleotide variants annotated on GRCh38. AlphaMissense substitution scores were obtained from Zenodo (doi: 10.5281/zenodo.10813168). Each ortholog pair from the orthology file was aligned by a global pairwise alignment (Needleman-Wunsch) with the BLOSUM62 substitution matrix, a gap opening penalty of 10 and a gap extension penalty of 0.5 using pwalign (v1.2.0; (*92*)). Positions that aligned as gaps were discarded.

## ACKNOWLEDGMENTS

We would like to thank Dr. Chris Brandl, Dr. Peter Stirling, Ecaterina Cozma and members of the Villén lab for helpful feedback on the manuscript. We thank Ariadna Llovet and Julian Ramos for supporting in-house proteomics software. We disclose that data exploration, analysis, and manuscript writing were supported by AI-based tools. The authors take full responsibility for the data, code, analyses, conclusions, and writing.

## DATA AND MATERIALS AVAILABILITY

The mass spectrometry proteomics data have been deposited to the ProteomeXchange Consortium via the PRIDE partner repository with the dataset identifier PXD085210 and 10.6019/PXD085210. The analyzed data presented in this manuscript can be explored through an interactive dashboard at https://yeast-ala-scanning.gs.washington.edu/

