## Supplemental Figures and Tables for "Proteome-wide alanine scanning using mistranslation maps thermal stability of over 50,000 protein variants"

**Affiliations:**
[1]Department of Genome Sciences, University of Washington; Seattle, 98105, USA
*Corresponding author. Email: jvillen@uw.edu


#### SUPPLEMENTAL FIGURES

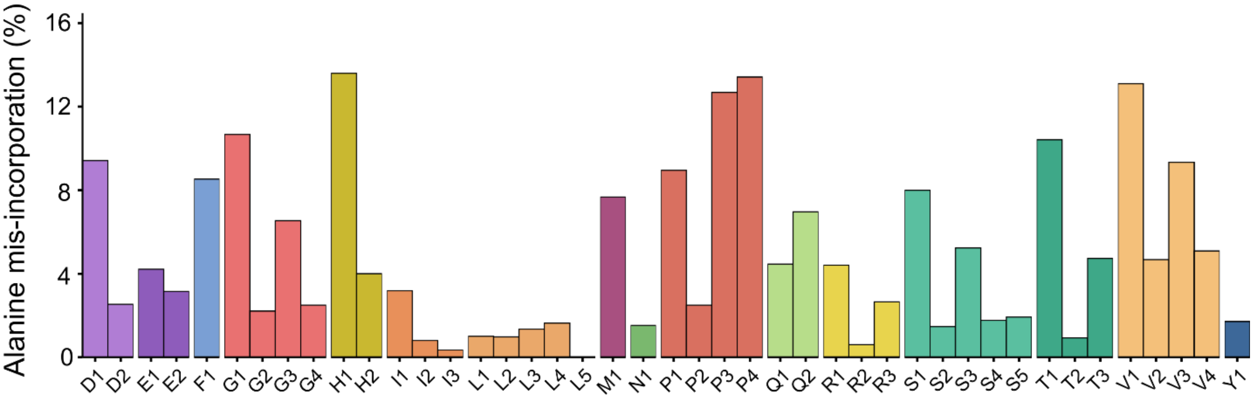


**Figure S1.** Alanine mis-incorporation percentage across strains expressing different engineered alanine tRNAs. Bars represent the proportion of residues with detected alanine mis-incorporation relative to the total number of measured residues for that amino acid for each strain.

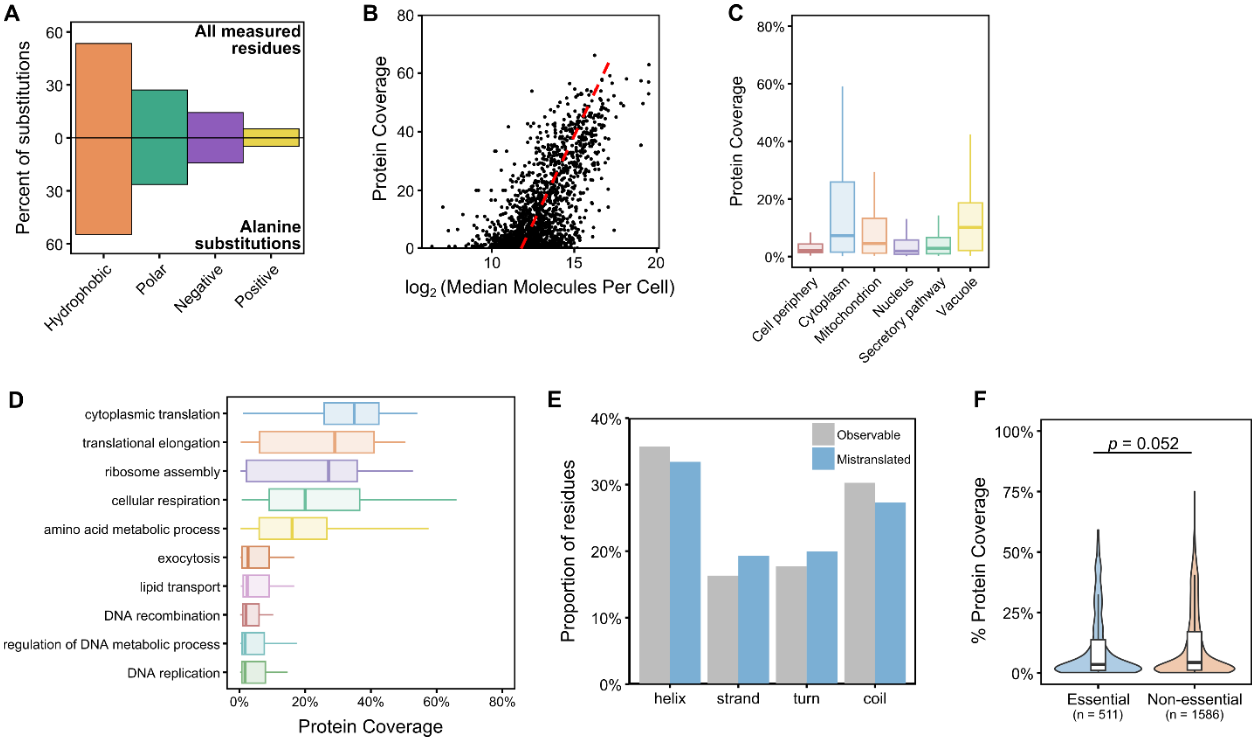


**Figure S2. Coverage of the proteome-wide alanine substitution dataset.** **(A)** Number of alanine substitutions quantified per amino acid class. **(B)** Protein coverage as a function of protein abundance. Each point represents one protein. Red dashed line indicates the line of best fit (Spearman $\rho = 0.593$; $p$-value $< 2.2 \times 10^{-16}$). Abundance data taken from Ho *et al.* (*2*). **(C)** Protein coverage distribution across subcellular localizations. Boxes show the interquartile range with the median indicated by the center line. Localization data taken from Huh *et al.* (*3*). **(D)** Protein coverage distribution across protein functional categories. The five GO slim biological process terms with the highest median coverage and five with the lowest median coverage are shown. Boxes show the interquartile range with the median indicated by the center line. **(E)** Proportion of residues in each secondary structure class for all mass spectrometry observable residues (gray) and quantified alanine substitution sites (blue). **(F)** Protein coverage distribution for essential and non-essential proteins. *P*-value from Kruskal-Wallis test is shown.

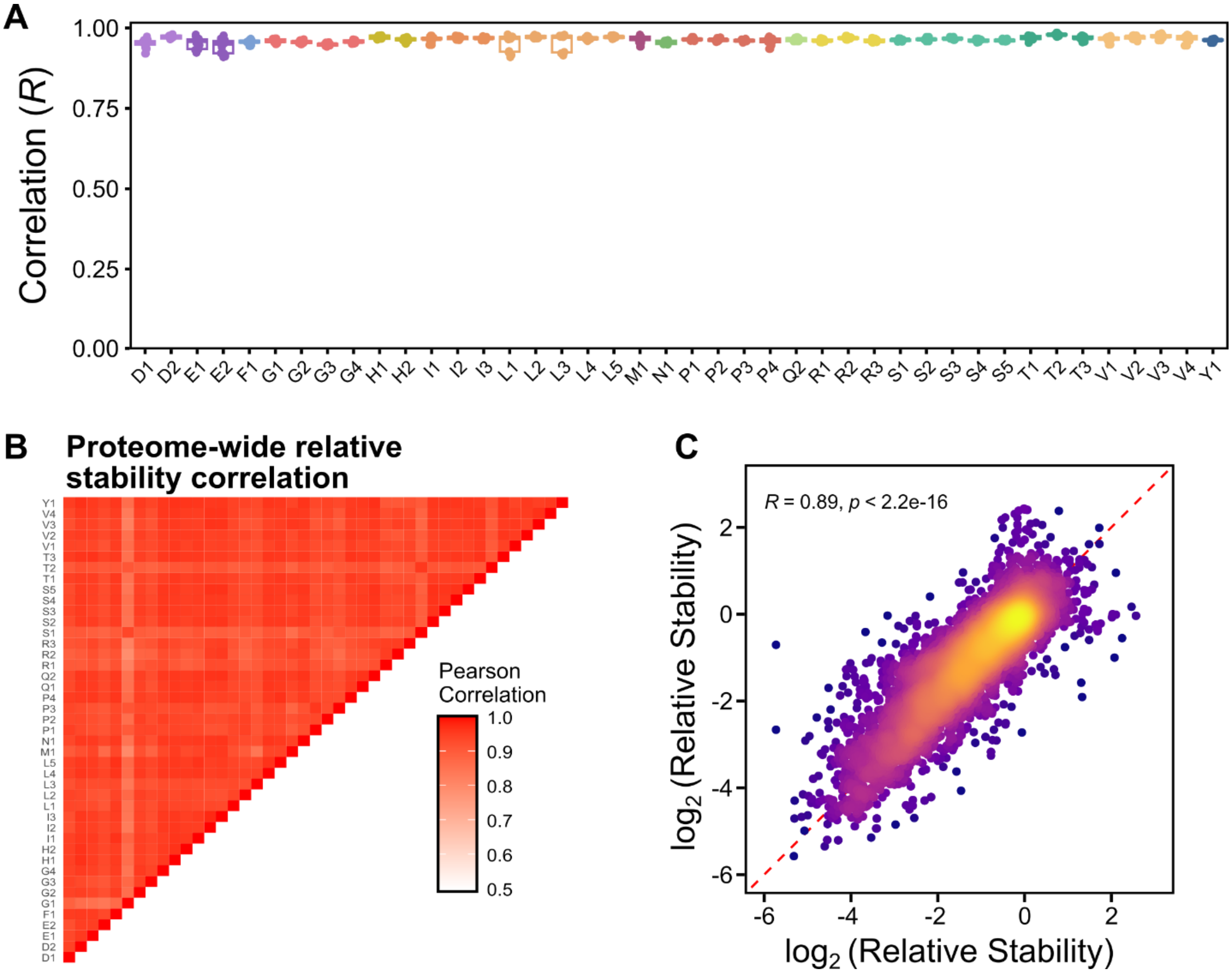


**Figure S3. Correlation between technical and biological replicates demonstrate relative stability measurements are robust. (A)** Pearson correlation of peptide-level relative stability (Rs) between replicates for each strain expressing an alanine mistranslating tRNA variant. Each point represents one pairwise replicate comparison. **(B)** Pearson correlation of proteome-wide Rs between all pairs of strains. **(C)** Correlation of $\log_2$ (Relative stability) for alanine substituted peptides independently observed in different mistranslating tRNA strains. Points are colored by density and the dashed red line marks the diagonal.

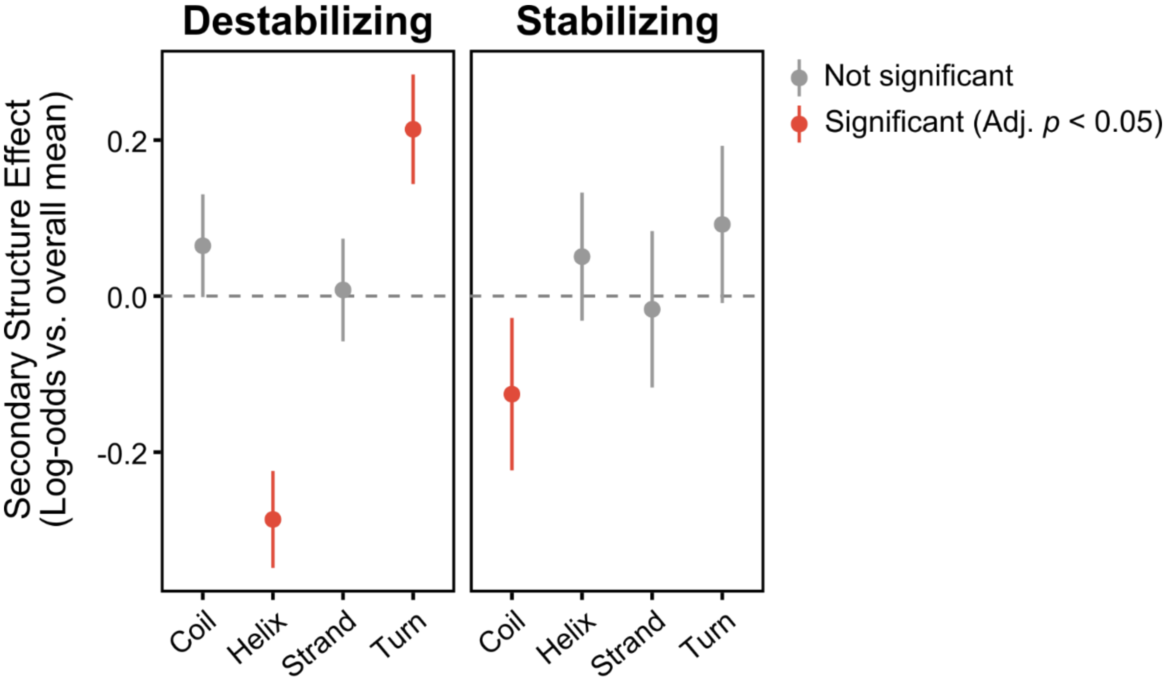


**Figure S4. Secondary structure enrichment for destabilizing and stabilizing alanine substitutions adjusted for solvent accessibility.** For each substitution outcome (destabilizing, left; stabilizing, right), a logistic regression was used to model substitution impact as a joint function of secondary structure category and relative solvent accessibility. Points show the effect on the log-odds of impact for each secondary structure element expressed relative to the overall mean across all four categories. Error bars are 95% confidence intervals. Points coloured red indicate statistically significant effects (Benjamini-Hochberg adjust $p$-value < 0.05).

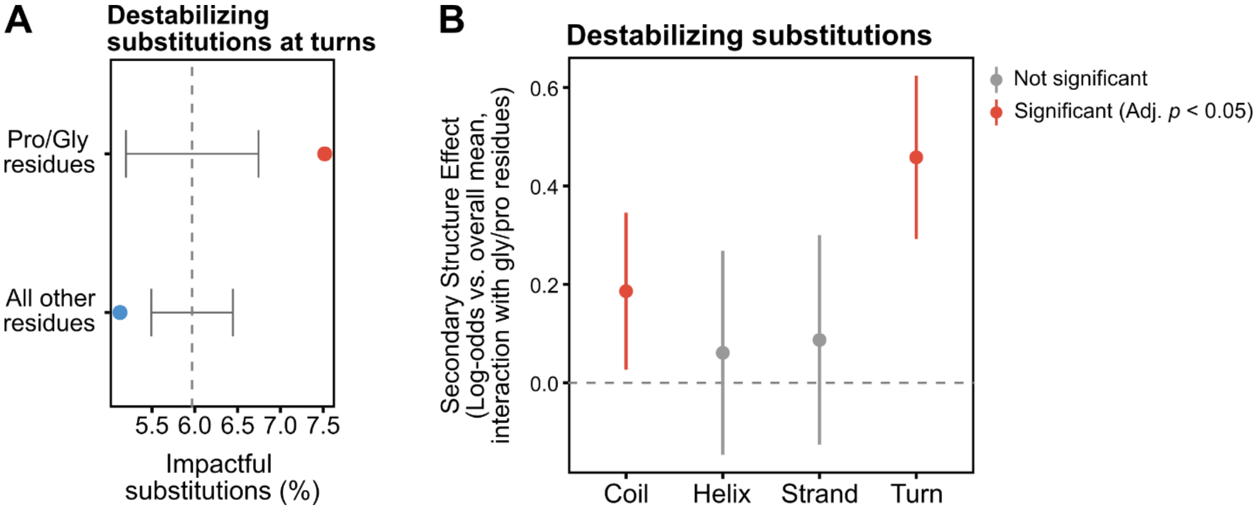


**Figure S5. Proline and glycine loss disproportionately drives destabilization at turns. (A)** Proportion of alanine substitutions that were destabilizing at proline or glycine residues and at all other residues within turns, compared with a binomial null model. The dashed line marks the destabilizing substitution rate across all turn residues and error bars show the 95% confidence interval of the binomial null for a group of the same size. Red indicates significant enrichment and blue significant depletion relative to the background (Benjamini-Hochberg adjusted $p < 0.05$) **(B)** Effect of proline/glycine identity within each secondary structure category from a logistic regression modelling destabilizing substitutions as a function of secondary structure category, relative solvent accessibility and their interaction with glycine/proline identity. Points show estimated change in log-odds of destabilization for proline/glycine residues compared to all other residues within each secondary structure category. Error bars represent 95% confident intervals. Red points are significant (Benjamini-Hochberg adjusted *p*-value < 0.05).

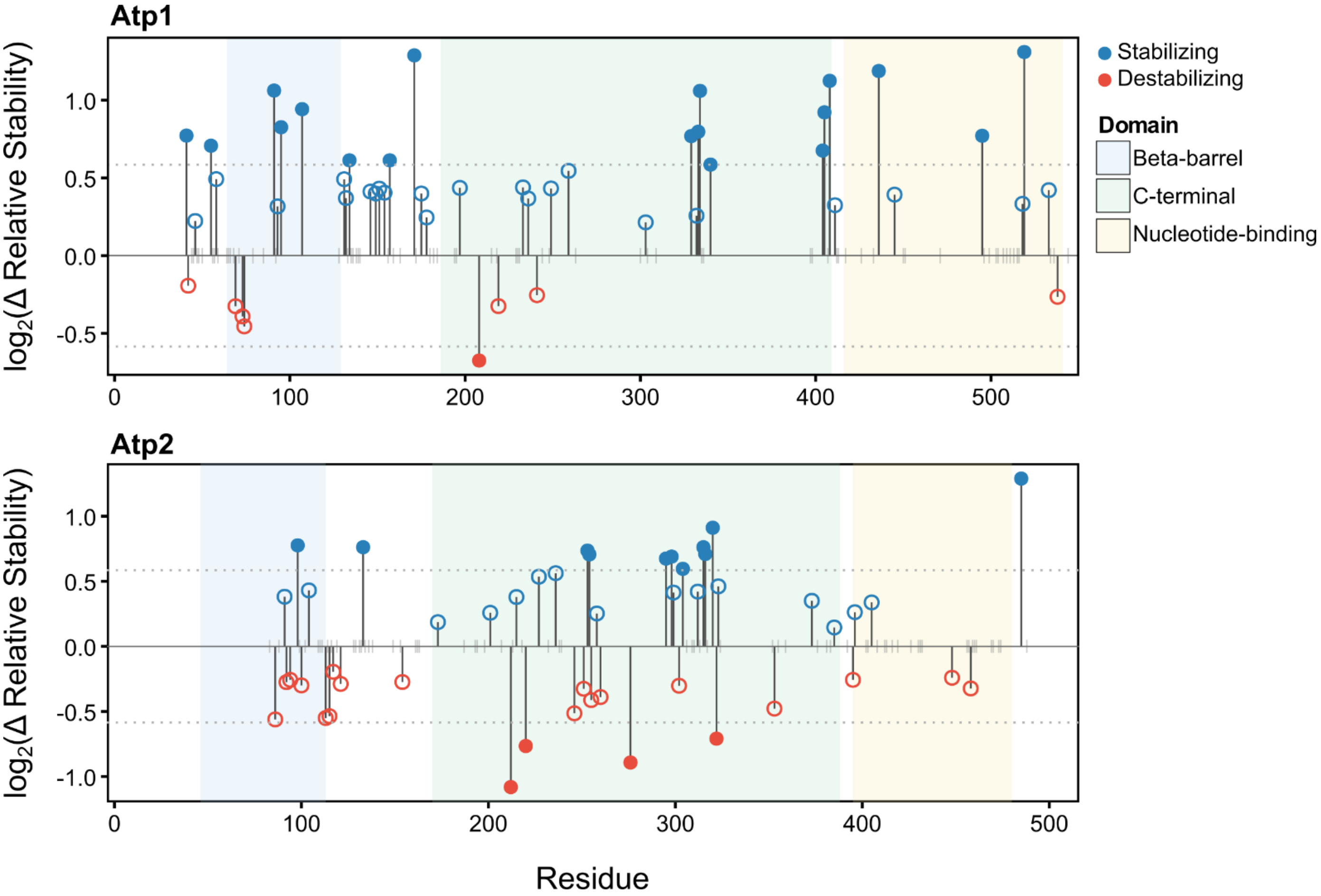



**Figure S6. Alanine substitution effects across the ATP synthetase F1 α and β subunits.** Lollipop plots of ΔRs for each measured position in Atp1 (α, top) and Atp2 (β, bottom) numbered by sequence position. Shaded regions mark Pfam domains. Grey ticks mark measured positions with no significant effect. Points mark positions with a significant effect (Benjamini-Hochberg adjusted $p < 0.05$), colored red for destabilizing and blue for stabilizing substitutions. Filled circles indicate substitutions that also exceed the effect-size threshold.

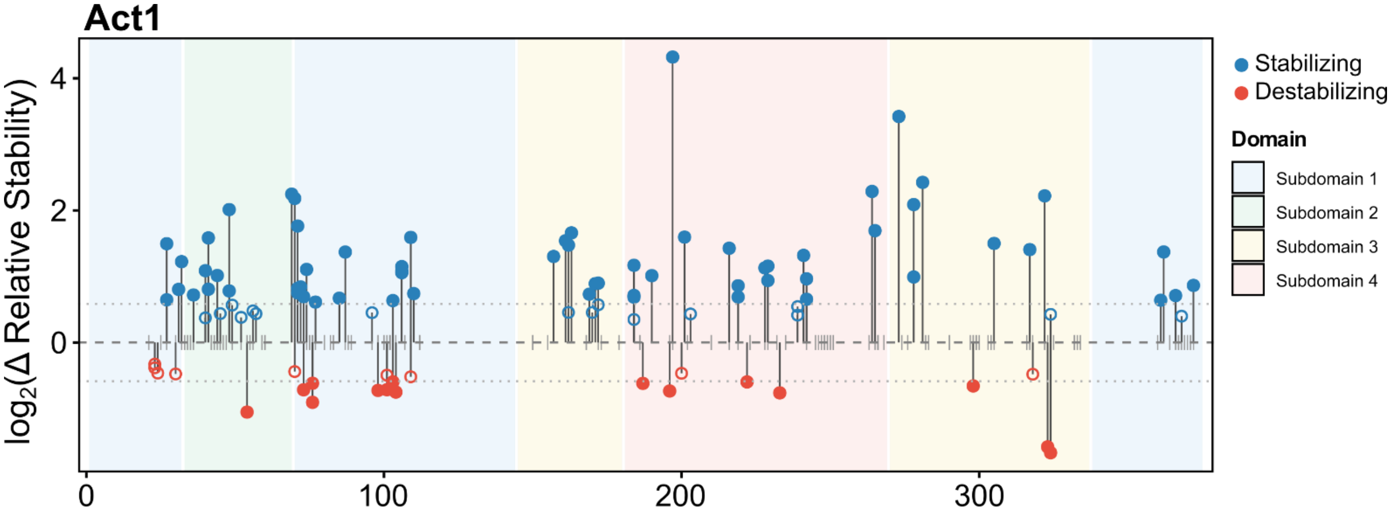


**Figure S7. Alanine substitution effects across actin.** Lollipop plot of $\Delta$Rs for each measured alanine substitution in actin (Act1). Shaded regions mark the four actin subdomains. Grey ticks mark measured substitutions with no significant effect. Points mark substitutions with significant effect (Benjamini-Hochberg adjust $p < 0.05$) colored red for destabilizing and blue for stabilizing. Filled circles indicate substitutions that also exceed the effect size threshold.

### SUPPLEMENTAL TABLES

**Table S1.** Yeast strains used in this study.

| **Strain** | **Genotype** | **Reference** |
| --- | --- | --- |
| CY8652 | *MATα his3Δ1 leu2Δ0 lys2Δ0 ura3Δ0 tTA*-URA3* | (*72*) |
| MBY102 | *MATα his3Δ1 leu2Δ0 lys2Δ0 ura3Δ0 tdh3::KanMX* | This study |
| MBY103 | *MATα his3Δ1 leu2Δ0 lys2Δ0 ura3Δ0 tdh3::KanMX tdh2::NatMX* | This study |

**Table S2.** Oligonucleotides used in this study

| Name | Sequence (5’-3’) | Description |
| --- | --- | --- |
| oMB007 | TGCGGCCATCAAAATGTATGG | KanMX_Check |
| oMB043 | AAAGGTCTCATATGTCTTTATCTTCAAAGTTGTC | Pgk1_Fwd |
| oMB044 | CCCGGTCTCAGGATTTATTTCTTTTCGGATAAGAAAG | Pgk1_Rev |
| oMB045 | GAAGGTATTGCAGCTGGCTGGCAAGGG | Pgk1_P306A_Fwd |
| oMB046 | CCAGCTGCAATACCTTCCTTGTCAGTGAC | Pgk1_P306A_Rev |
| oMB047 | CAATGGTGCAGAATCTAGAAAGTTGTTTGC | Pgk1_P316A_Fwd |
| oMB048 | GATTCTGCACCATTGTCCAACCCTTGC | Pgk1_P316A_Rev |
| oMB110 | GGGGGTCTCATATGGTTAGAGTTGCTATTAACG | Tdh3_Fwd |
| oMB111 | GGGGGTCTCAGGATTCATTAAGCCTTGGCAACGTGTTCAAC | Tdh3_Rev |
| oMB112 | GGGGGTCTCAGGATTCATTAGCCTTTATCATCATCGTCCTTATAATCGGATCCAGCCTTGGCAACGTGTTCAAC | Tdh3_Flag_Rev |
| oMB113 | GATGACCACTGCTCACTCTTTGACTGCTACTCAAAAG | Tdh3_V176A_Fwd |
| oMB114 | CAAAGAGTGAGCAGTGGTCATCAAACCTTCTTC | Tdh3_V176A_Rev |
| oMB117 | GCTATCCCATCCTCCACCGGTG | Tdh3_I204A_Fwd |
| oMB118 | GTTACCGGAAGCGGTTCTAC | Tdh3_I204A_Rev |
| oMB119 | GCTAGAGTCCCAACCGTCGATG | Tdh3_F231A_Fwd |
| oMB120 | AGCCATACCGGTCAACTTAC | Tdh3_F231A_Rev |
| oMB121 | GCTGAAGACGCTGTTGTCTCCTC | Tdh3_T275A_Fwd |
| oMB122 | GTAACCCAAAACACCCTTCAA | Tdh3_T275A_Rev |
| oMB123 | GCTATCAAGAAGGTTGTTAAGGCTG | Tdh3_E255A_Fwd |
| oMB124 | ATCGTAGGTGGTTTCCTTGTTC | Tdh3_E255A_Rev |
| oMB125 | AAGAACTTAGTTTCGAATAAACACACATAAACAAACAAAATGCGTACGCTGCAGGTCGAC | Tdh3Del_Fwd |
| oMB126 | AGAAAATTTATTTAAATGCAAGATTTAAAGTAAATTCACTTAATCGATGAATTCGAGCTC | Tdh3Del_Rev |
| oMB127 | AAACGGGCACAACCTCAATGG | Tdh3Del_Check |
| oMB131 | GTTTCAAATTAAATTCATCACACAAACAAACAAAACAAAATGCGTACGCTGCAGGTCGAC | Tdh2Del_Fwd |
| oMB132 | ATAAAAACTAAATCATTAAAGTAACTTAAGGAGTTAAATTTAATCGATGAATTCGAGCTC | Tdh2Del_Rev |
| oMB135 | AACAAAGCCTAGTGGAACTCG | Tdh2Del_Check |
| oMB138 | GGGGTCTCATATGGCTAGAACTTTCTTTGTCG | Tpi1_Fwd |
| oMB140 | GGGGTCTCAGGATTCATTAGTTTCTAGAGTTGATGATATCAAC | Tpi1_Rev |
| oMB148 | TTACTTCCACGCGGATGACAAGTTC | Tpi1_E104A_Fwd |
| oMB151 | GATCTTCTTTCGGAGTGAC | Tpi1_E104A_Rev |
| oMB154 | TGGTGCTTTCGCGGTGAAAACTC | Tpi1_T75A_Fwd |

| | | |
|---|---|---|
| oMB155 | GAAGCCTTCAAGTAGGCGT | Tpi1_T75A_Rev |
| oMB144 | TGTCGGTGGTGCGTTTAAATTAAACGGTTC | Tpi1_N10A_Fwd |
| oMB145 | AAGAAAGTTCTAGCCATAG | Tpi1_N10A_Rev |
| oMB146 | TCCAGCTACCGCGTTAGACTACTCTGTCTC | Tpi1_Y46A_Fwd |
| oMB147 | GGACAGATAACAACTTCGAC | Tpi1_Y46A_Rev |
| oMB162 | CTTGCCAGTCGCGTTCATCATTGCTGATG | Pgk1_D238A_Fwd |
| oMB163 | ACGACTTCGACACCCTTG | Pgk1_D238A_Rev |
| oMB164 | CCCGGTCTCATATGACTAAATCTGAGCAGCAAG | Cys4_Fwd |
| oMB165 | GGGGGTCTCAGGATTCATTATGCTAAGTAGCTCAGTAAATC | Cys4_Rev |
| oMB166 | TCTCTCTGAGGCGCTAAGAAAACTATCAATC | Cys4_L419A_Fwd |
| oMB167 | GTAACTAAACCAGACAACTTG | Cys4_L419A_Rev |
| oMB168 | TGGTACTGGTGCGACTATTAGCGGTATTTC | Cys4_G199A_Fwd |
| oMB169 | GCACCAGCAACAACAGCGC | Cys4_G199A_Rev |
| oMB170 | TTCTGGTAACGCGGGTATCGGTC | Cys4_T85A_Fwd |
| oMB171 | GTAGGTTCGATCAGAGTAG | Cys4_T85A_Rev |
| oMB172 | TACTCTGATCGCGCCTACTTCTG | Cys4_E79A_Fwd |
| oMB173 | GATCTGGAAGGATGAATTC | Cys4_E79A_Rev |

**Table S3.** Plasmids generated in this study.

| Name | Description |
| --- | --- |
| pMB022 | *TEF2pr-PGK1-ENO2tr-LEU2* centromeric yeast plasmid |
| pMB023 | *TEF2pr-pgk1-P306A-ENO2tr-LEU2* centromeric yeast plasmid |
| pMB024 | *TEF2pr-pgk1-P316A-ENO2tr-LEU2* centromeric yeast plasmid |
| pMB071 | *TDH3* coding sequence without *Bsa*I sites in pUCIDT (Kan) Golden Gate vector |
| pMB072 | *TEF2pr-TDH3-ENO2tr-LEU2* centromeric yeast plasmid |
| pMB073 | *TEF2pr-tdh3-V176A-ENO2tr-LEU2* centromeric yeast plasmid |
| pMB075 | *TEF2pr-tdh3-V176A-FLAG-ENO2tr-LEU2* centromeric yeast plasmid |
| pMB077 | *TEF2pr-TDH3-FLAG-ENO2tr-LEU2* centromeric yeast plasmid |
| pMB078 | pUCIDT-KanGoldenGate-*tdh3-T275A* |
| pMB079 | pUCIDT-KanGoldenGate-*tdh3-E255A* |
| pMB080 | pUCIDT-KanGoldenGate-*tdh3-F231A* |
| pMB082 | pUCIDT-KanGoldenGate-*tdh3-I204A* |
| pMB083 | *TEF2pr-tdh3-T275A-ENO2tr-LEU2* centromeric yeast plasmid |
| pMB084 | *TEF2pr-tdh3-E255A-ENO2tr-LEU2* centromeric yeast plasmid |
| pMB085 | *TEF2pr-tdh3-F231A-ENO2tr-LEU2* centromeric yeast plasmid |
| pMB086 | *TEF2pr-tdh3-I204A-ENO2tr-LEU2* centromeric yeast plasmid |
| pMB087 | *TEF2pr-TDH3-ENO2tr-URA3* centromeric yeast plasmid |
| pMB090 | *TEF2pr-tdh3-E255A-FLAG-ENO2tr-LEU2* centromeric yeast plasmid |
| pMB091 | *TEF2pr-tdh3-F231A-FLAG-ENO2tr-LEU2* centromeric yeast plasmid |
| pMB092 | *TEF2pr-tdh3-I204A-FLAG-ENO2tr-LEU2* centromeric yeast plasmid |
| pMB096 | *TEF2pr-tdh3-T275A-FLAG-ENO2tr-LEU2* centromeric yeast plasmid |
| pMB097 | pUCIDT-KanGoldenGate-*tdh3-I204A,F231A* |
| pMB099 | *TEF2pr-tdh3-V176A, I204A-ENO2tr-LEU2* centromeric yeast plasmid |
| pMB100 | *TEF2pr-tdh3-V176A, F231A-ENO2tr-LEU2* centromeric yeast plasmid |
| pMB101 | *TEF2pr-tdh3-V176A, I204A, F231A-ENO2tr-LEU2* centromeric yeast plasmid |
| pMB102 | *TEF2pr-tdh3-I204A, F231A-ENO2tr-LEU2* centromeric yeast plasmid |
| pMB103 | *TEF2pr-tdh3-V176A, I204A-FLAG-ENO2tr-LEU2* centromeric yeast plasmid |
| pMB104 | *TEF2pr-tdh3-V176A, F231A-FLAG-ENO2tr-LEU2* centromeric yeast plasmid |
| pMB105 | *TEF2pr-tdh3-V176A, I204A, F231A-FLAG-ENO2tr-LEU2* centromeric yeast plasmid |
| pMB106 | *TEF2pr-tdh3-I204A, F231A-FLAG-ENO2tr-LEU2* centromeric yeast plasmid |
| pMB095 | *TEF2pr-TPI1-ENO2tr-LEU2* centromeric yeast plasmid |
| pMB107 | *TEF2pr-tpi1-E104A-ENO2tr-LEU2* centromeric yeast plasmid |

| | |
|---|---|
| pMB126 | *TEF2pr-tpi1-T75A-ENO2tr-LEU2* centromeric yeast plasmid |
| pMB127 | *TEF2pr-tpi1-N10A-ENO2tr-LEU2* centromeric yeast plasmid |
| pMB128 | *TEF2pr-tpi1-Y46A-ENO2tr-LEU2* centromeric yeast plasmid |
| pMB158 | *TEF2pr-CYS4-ENO2tr-LEU2* centromeric yeast plasmid |
| pMB159 | *TEF2pr-pgk1-D238A-ENO2tr-LEU2* centromeric yeast plasmid |
| pMB164 | *TEF2pr-cys4-L419A-ENO2tr-LEU2* centromeric yeast plasmid |
| pMB165 | *TEF2pr-cys4-G199A-ENO2tr-LEU2* centromeric yeast plasmid |
| pMB166 | *TEF2pr-cys4-T85A-ENO2tr-LEU2* centromeric yeast plasmid |
| pMB167 | *TEF2pr-cys4-E79A-ENO2tr-LEU2* centromeric yeast plasmid |
